# Chromosome mis-segregation biases revealed by Micronucleus and same-cell Main nucleus genome analysis (MnM-Seq)

**DOI:** 10.64898/2026.12.06.771715

**Authors:** Robin Xu, Alexander Kukalev, Lotte Brückner, Nikoleta Pateraki, Madison Pilon, Sergej Herzog, Frank Dubois, Anne Flörcken, Ana Pombo, Stamatis Papathanasiou, Anton G. Henssen

**Affiliations:** Department of Pediatric Oncology/Hematology, Charité-Universitätsmedizin Berlin, Berlin, Germany; Experimental and Clinical Research Center (ECRC), Berlin, Germany; Max Delbrück Center for Molecular Medicine, Berlin, Germany; Institute of Molecular Biology, Mainz, Germany; Institute of Pathology, Charité-Universitätsmedizin Berlin, corporate member of Freie Universität Berlin, Humboldt-Universität zu Berlin, Berlin, Germany; Department of Hematology, Oncology, and Tumor Immunology, Charité-Universitätsmedizin Berlin, Freie Universität Berlin, Humboldt-Universität zu Berlin, Berlin Institute of Health, Berlin, Germany; German Cancer Consortium (DKTK), partner site Berlin, and German Cancer Research Center (DKFZ), Heidelberg, Germany

## Abstract

Mis-segregated chromosomes are frequently encapsulated into micronuclei, spatially distinct extranuclear structures adjacent to the primary (main) nucleus. Micronuclei contribute to tumour evolution through the generation of simple and complex rearrangements, highlighting the need for methods to systematically profile the identity of the micronuclear genomic content. Here, we present micronucleus and main nucleus sequencing (MnM-seq), a laser-microdissection-based method for parallel genomic profiling of the micronuclear and its corresponding primary nuclear content of the same single cell. We benchmarked MnM-seq on micronuclei containing CRISPR-Cas9 cleavage-induced acentric chromosome fragments. MnM-seq accurately resolved the CRISPR-Cas9 mediated breakpoint and targeted haplotype. MnM-seq also captured known chromosome biases of micronucleation induced by pharmacological perturbation of microtubule polymerisation or spindle assembly checkpoint. While both drug classes mainly generated whole chromosome mis-segregation, microtubule depolymerisation induced micronuclei with an increased number of fragments. Moreover, MnM-seq was able to detect micronucleated extrachromosomal DNA (ecDNA) in cancer cells. Finally, MnM-seq was applied to primary liposarcomas and detected pathognomonic *MDM2* amplifications in micronuclei. Thus, MnM-seq enables accurate assessment and analysis of paired micronuclear and nuclear genomic content, combined with spatial information in patient samples, which has the potential to uncover clinically relevant insights about chromosomal instability in cancer.

## Introduction

Faithful chromosome segregation in mitosis is essential for inheriting a full set of disomic chromosomes to each daughter cell. Its failure can lead to abnormal karyotypes, which is a hallmark in disease, highlighted by the prevalence of aneuploidies in cancer^1–4^. Cancer cells can furthermore undergo rapid karyotype changes by consecutive rounds of chromosome mis-segregation, a process termed chromosomal instability (CIN)^5^. CIN has been suggested to fuel genetic instability as a major driver of tumour evolution^6–8^ with physiological implications in cancer progression, drug resistance^9,10^ and metastasis^11^.

Different mechanisms contribute to chromosome mis-segregation in mitosis. For example, faulty microtubules to kinetochore attachments, cohesion fatigue or spindle assembly checkpoint malfunction lead to mitotic errors^12^. A common manifestation of chromosome segregation errors is their encapsulation into a micronucleus (MN), extranuclear structures that are spatially distinct from the primary nucleus. Micronuclei are a hallmark nuclear atypia in cancer^13^ and have been used to assay genotoxic stress^14^ and as a potential prognostic marker for disease progression^15^. They can carry whole chromosomes or acentric fragments^16^. Extrachromosomal DNA (ecDNA), large oncogene-containing DNA rings lacking a canonical centromere, also frequently segregates into micronuclei in the absence of canonical chromatin^17–20^, which impacts cancer cell fitness and patient outcome in neuroblastoma^17^. Micronuclear envelopes are rupture-prone^21–24^, frequently exposing chromatin to the cytoplasm which may lead to context-specific immunogenicity^7,11,25,26^. Moreover, MN can contribute to tumour evolution through the generation of simple and complex rearrangements, such as chromothripsis^27,28^. More recently, micronuclear transit was shown to alter chromatin state with persistent transcriptional defects, contributing to long-term phenotypic heterogeneity and plasticity^29,30^. Thus, micronuclei are a common and clinically relevant manifestation of mitotic errors with central role in genome, and potentially in epigenome, evolution in cancer.

Chromosome mis-segregation has specific chromosome biases after pharmacologically induced mitotic errors. Specifically, chromosomes in the nuclear periphery tend to missegregate at a higher frequency compared to the smaller, internal chromosomes^31,32^. However, the physiological relevance of such chromosome mis-segregation biases is understudied partly due to the lack of technologies that directly profile chromosome content in micronuclei and matched primary nuclei from human tissue.

Current micronucleus profiling methods are sparse and mostly rely on purifying micronuclei using sucrose-gradient centrifugation^19,33,34^, improved by additional purification by fluorescence-activated cell sorting (FACS)^35^. While such methods have successfully assessed micronuclei in bulk, more recently, single micronuclei have been sequenced after FACS sorting^31^. However, because such methods rely on micronuclei isolated from bulk cell lysates, paired primary nucleus context and spatial information are lost. This limits applicability to rare phenotypes and requires large cell numbers. Other methods rely on live-cell imaging and subsequent tagging via photolabelling and FACS^36^ or contact free laser microdissection, where micronucleated DNA is inferred from transcriptomic copy-number states of single cell families^30^. Although these techniques offer high spatial or temporal resolution, they rely on genetically engineered cells, limiting their use to artificial systems. To our knowledge, none of the currently existing methods has been applied to patient tissue to dissect mis-segregation patterns in a disease context.

To address this gap, we developed micronucleus and main nucleus sequencing (MnM-seq), a method for parallel genomic profiling of MN and corresponding primary nuclei from single cells in cell lines and frozen tissue. We demonstrate that this platform allows systematic interrogation of mitotic errors in human cancer patients, which will facilitate future studies of genome instability.

## Results

### Same-cell paired chromosome content analysis of micronucleus and main nucleus sequencing (MnM-seq)

Understanding the DNA content of mitotic mis-segregation events in micronuclei in diverse disease and biological contexts requires sub-cellular spatial resolution. We set out to develop single micronucleus and main nucleus sequencing (MnM-seq) by performing sub-cellular micronucleus and primary (main) nucleus laser-microdissection followed by high-throughput short read sequencing (Fig. 1a).

**Fig. 1:**
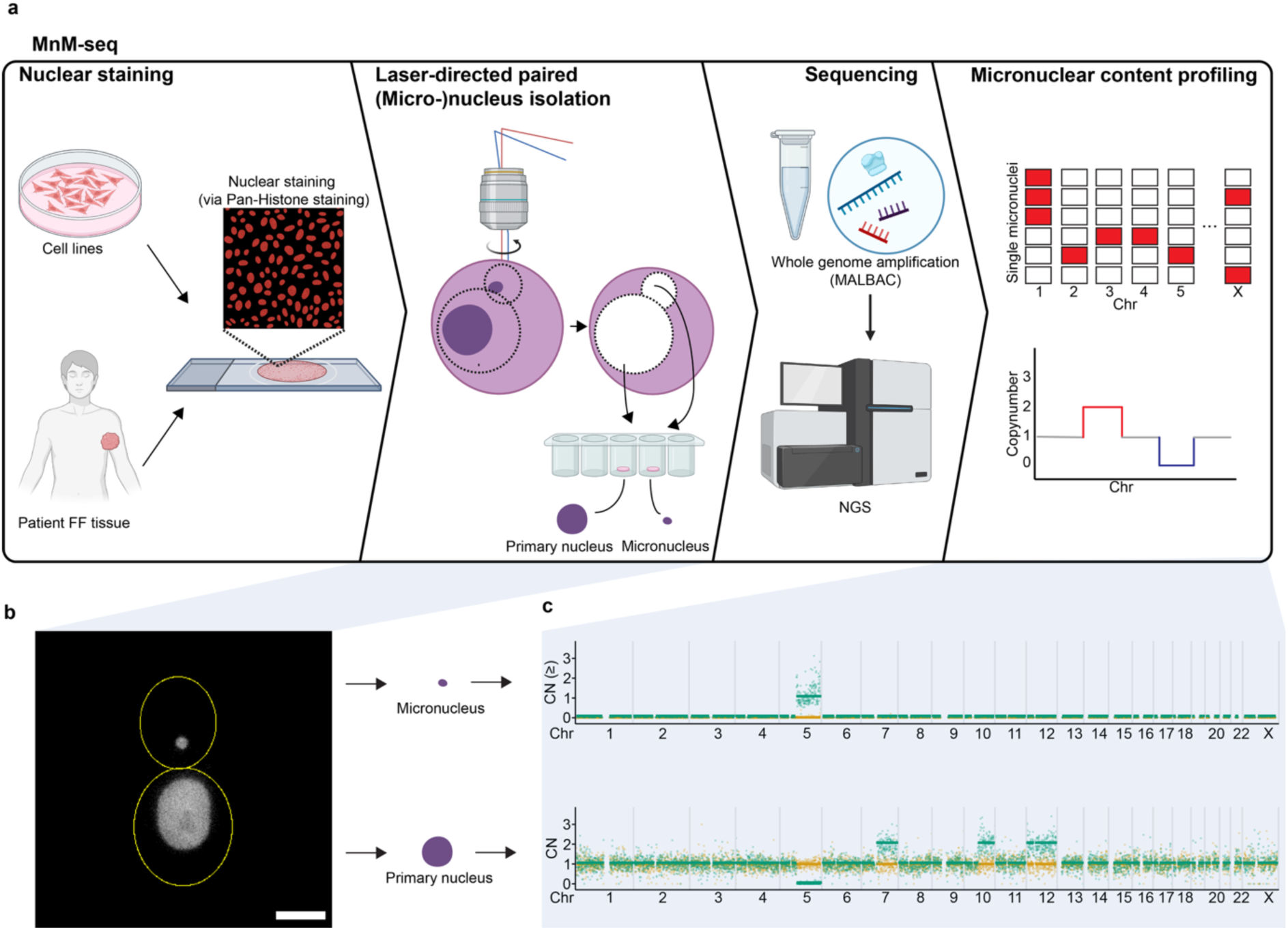
Workflow of MnM-seq. a. Workflow of MnM-seq. MnM-seq allows for parallel genetic profiling of chromosome mis-segregation events in a primary (main) nucleus and its corresponding micronucleus at subnuclear resolution. PFA-fixed cell lines or fresh frozen material is immunolabelled for chromatin (via anti-pan-Histone). Micronucleus and primary nucleus pairs are visualised and separately collected by laser-microdissection. Collected material is subjected to whole genome amplification via MALBAC and Next-Generation-Sequencing (NGS) to profile chromosome mis-segregation patterns. Copy number profiles are generated for micronuclei and, when available, paired primary nuclei. b. Exemplary photomicrograph of a primary nucleus and corresponding micronucleus before laser-microdissection. Yellow lines show masks for laser-directed membrane cutting. Scalebar: 10 µm. c. Copy number profiles of the micronucleus/primary nucleus pair from b). Per bin (500 kb) genomic copy number (dots) and segmentation (lines), stratified by haplotype (green: hap1; yellow: hap2), are shown.

Central to MnM-seq is its compatibility with fixation, allowing its flexible use in a wide array of cell line models and tissue samples to even detect micronuclei in samples with low abundance. Cultured cells or tissue sections were seeded on PEN-membrane slides, fixed with paraformaldehyde and followed by standard immunofluorescence staining to visualise chromatin and identify micronuclei and primary nuclei. Using a laser microdissection-capable microscope and a high magnification objective, micronuclei and primary nuclei of a single cell were sequentially cut (Fig. 1a, b; Supplementary Fig. 1) and separately collected into coated polymerase chain reaction (PCR)-cap strips. To allow for amplification of ultra-low-input DNA from individual micronuclei, which may contain sub-chromosomal amounts of genetic material, a whole genome amplification (WGA) strategy from genome architecture mapping (GAM)^37^ was used and adapted to amplify small fixed DNA amounts based on Multiple Annealing and Looping Based Amplification Cycles (MALBAC)^38^. After library preparation and paired-end sequencing, arm-level copy number profiles were computed for micronuclei and matched primary nuclei (Fig. 1c).

### MNM-seq accurately resolves specific chromosome arm micronuclei after CRISPR-Cas9-induced targeted mis-segregation

We previously showed that double stranded breaks through CRISPR-Cas9 cleavage can lead to the formation of acentric fragments, which can subsequently mis-segregate into a micronucleus after mitosis if not repaired^39^. To benchmark MnM-seq, we induced specific micronucleus formation through allele-specific cleavage on the q arm of chromosome 5 and assessed the DNA content of paired micronuclei and primary nuclei (Fig. 2a, Supplementary Fig. 2a). Immortalized RPE-1 cells synchronized at G2 phase were transfected with a preassembled Cas9 ribonucleoprotein (RNP) and allele specific sgRNA targeting 5q, as previously described^30,39^, fixed 22h post-transfection and subjected to MnM-seq (Fig. 2a, Supplementary Fig. 2a). Targeting a single 5q allele can lead to different distribution patterns of its sister chromatid copies after mitosis depending on the actual number of allele copies cut. For example, in daughter cells in which both copies are cut and chromosome 5q is sequestered into a micronucleus, the corresponding primary nucleus may retain the other chromosome 5 chromatid copy. If the primary nucleus inherited no affected chromosome 5 chromatid, this primary nucleus would exhibit a loss of 5q (Fig. 2a,b; Supplementary Fig. 2a,b) and the corresponding micronucleus may contain 1 or 2 copies of the acentric fragment. In these cases, the first scenario would yield a net copy number gain of the affected allele, while the second case would yield a copy number neutral or net gain of the 5q chromatid. By sequencing the primary nucleus and its corresponding micronucleus, MnM-seq is able to unmask a subset of these scenarios, which would stay hidden if not independently sequenced (Fig. 2b).

**Fig. 2.**
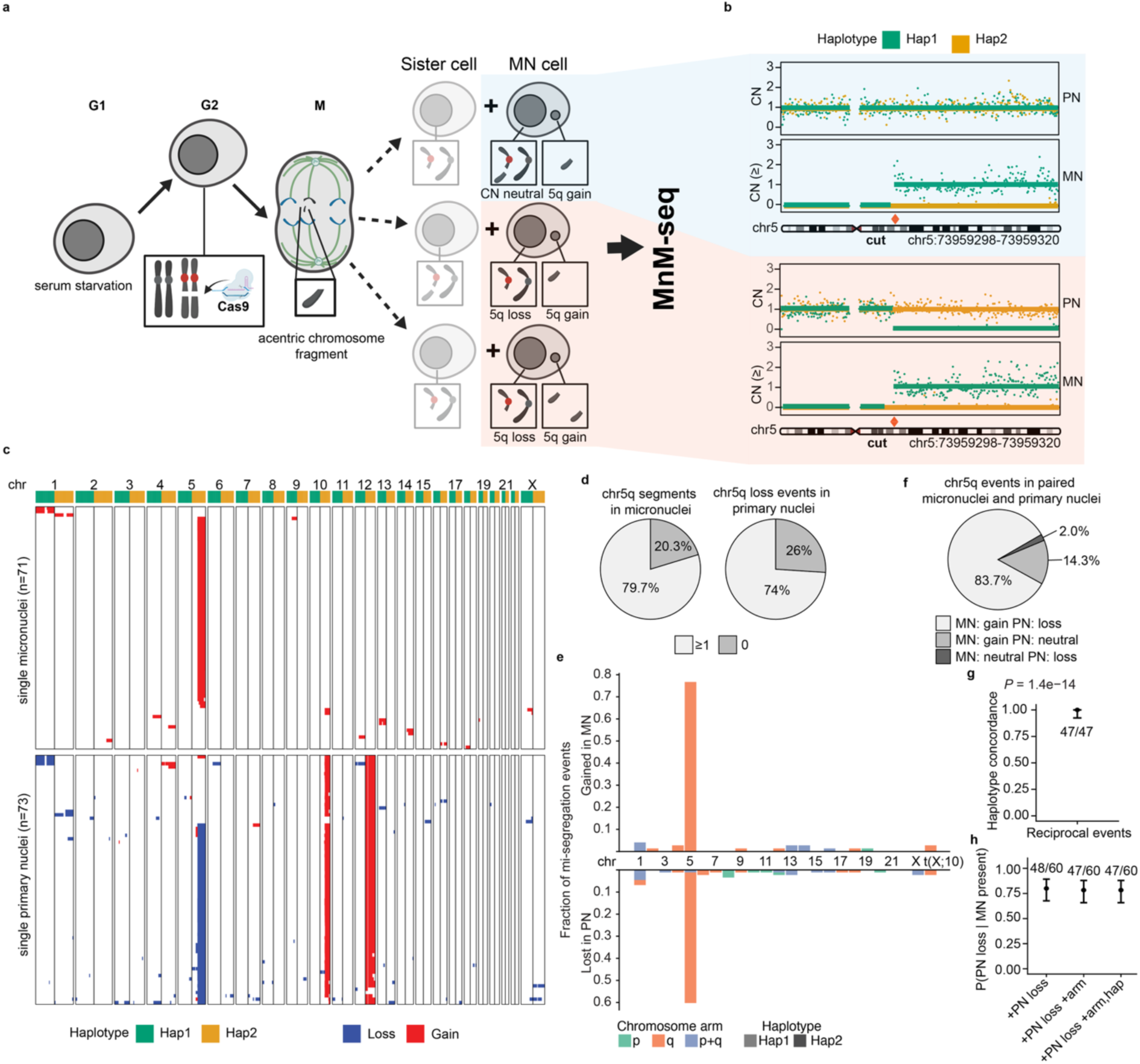
MnM-seq accurately resolves chromosomal arm micronucleation after CRISPR-Cas9-induced chr5q mis-segregations. a. Experimental design. RPE-1hTERT cells are synchronised by serum-starvation at G1/S. Acentric fragments are generated via Cas9-mediated cutting of a single allele of the chr5q locus in G2. Cells were fixed after the subsequent division and subjected to MnM-seq. Potential segregation outcomes (for cases in which both alleles are affected by Cas9-mediated cutting; additional outcomes are described in Supplementary Fig. 2a) for both daughter cells are shown (low opacity: daughter cell is not collected for MnM-seq). Different distribution patterns of the cut allele are shown in blue/red. b. Example of a copy number neutral primary nucleus (top panel) and primary nucleus with copy number loss (bottom panel) of a 5q-micronucleus inheriting cell. Absolute copy number profiles for chromosome 5 in the primary nucleus (PN) and micronucleus (MN), presented by haplotype (green: hap1, yellow: hap2). Red arrow indicates sgRNA target site. c. Heatmap of mis-segregation events in single micronuclei (top; n=71) and single primary nuclei (bottom; n=73). Top annotation, green: Haplotype 1; yellow: Haplotype 2. Colour indicate gain (red) and loss (blue) events. d. Quantification of chr5q mis-segregation events in micronuclei and primary nuclei as percentage of samples containing a 5q event. e. Fraction of mis-segregation events pertaining each chromosome of all mis-segregation events, stratified by chromosome and chromosome arm. f. Percentage of chr5q mis-segregation outcomes in primary nucleus/micronucleus pairs from a single cell. ‘MN: gain PN: loss’: chr5q is detected in the micronucleus, chr5q is lost in the primary nucleus; ‘MN: gain PN: neutral: chr5q is detected in the micronucleus, chr5q is copy number neutral in the primary nucleus, ‘MN: neutral PN: loss’: chr5q is not detected in the micronucleus, chr5q is lost in the primary nucleus. g. Per cell haplotype concordance for events in which the primary nucleus lost the micronucleated chromosome (fragment) (reciprocal events). Concordance is presented as fraction of these events in which the homolog detected in the micronucleus was lost from the primary nucleus. Dot: observed fraction; Error bars: confidence interval (95% Clopper–Pearson exact). P-value (two-sided exact binomial test) is shown. h. Proportion of mis-segregation events in micronuclei, in which the affected chromosome is lost in the corresponding primary nucleus, stratified by events where: the chromosome in the PN matches the MN chromosome (+PN loss), the chromosome and chromosome arm in the PN matches the MN chromosome (+PN loss +arm), the chromosome, arm and haplotype in the PN matches the MN chromosome (+PN loss + arm +hap). Dot: observed fraction; Error bars: confidence interval (95% Clopper–Pearson exact); labels: concordant/total events.

To assess whether MnM-seq reliably captures those acentric fragments, we assessed the ability to recover the exact Cas9-induced breakpoints at the 5q target site in micronuclei. At 500 kb bin size resolution, 96.4% (54/56) of all micronuclear 5q copy number breakpoints coincided with the designed sgRNA target site (chr5:73959298-73959320) (Fig. 2b,c), showing that MnM-seq has sufficient sensitivity and specificity to accurately detect and recover copy number changes in MN at arm-level resolution. We then estimated the fraction of micronuclei containing the targeted 5q chromosome arm by assigning each sequencing read to the corresponding haplotype. We observed that the majority (79%, *n* = 56/71) of micronuclei contained the chromosome 5q fragment (Fig. 2c,d,e). All of these 5q fragments originated from the Cas9-targeted haplotype (Fig. 2c,d; Supplementary Fig. 3a). Reciprocally, 74% (*n* = 54/73) of primary nuclei exhibited a copy number loss of the same chromosomal fragment (Fig. 2c,d; Supplementary Fig. 3a). Thus, MnM-seq accurately recovers the content of micronuclei and primary nuclei after Cas9-induced chromosome arm mis-segregation.

Because MnM-seq measures the micronucleus and primary nucleus content of the same cell, we next analysed distribution patterns in micronucleus/primary nucleus pairs. Notably, 85.7% (42/49) of all 5q micronucleation events were accompanied by reciprocal loss in the corresponding primary nucleus (Fig. 2c,f; Supplementary Fig. 4). In such pairs where the same chromosome was present in the micronucleus and lost in the primary nucleus, the haplotype matched (47/47), suggesting that the majority of MN captured represent either normal segregation to the correct daughter cell and compartmentalisation in the MN, or abnormal segregation to the wrong cell and compartmentalisation in the MN of an additional chromosomal arm copy (Fig. 2a,g, Supplementary Fig. 3b). Micronucleated material may not derive from a preceding newly occurring mis-segregation event during mitosis, for example in cases, where a micronucleus is persistent for more than one generation or chromosomal material is asymmetrically distributed for example through the generation of chromatin bridges and appears as neutral in the primary nucleus. We therefore traced chromosomes in micronuclei, which corresponded to a copy number loss in the primary nucleus and stratified by the chromosome lost, chromosome arm retained and chromosome arm and haplotype retained. After Cas9-cutting of a 5q homolog, we observed that >75% of the micronucleated chromosomes had corresponding losses in the matched primary nucleus. This suggests that these events derive from normal segregation, where the cut arm segregates to the correct daughter cell but is incorporated into a micronucleus or from cases of abnormal segregation, where an additional copy is segregated into a micronucleus, which would correspond to half of the abnormal segregation cases assuming unbiased segregation (Fig. 2h, Supplementary Fig. 3c,d). Although we cannot fully distinguish normal from abnormal segregation scenarios due to the inability to infer absolute CN in the MN (Fig. 2a, Supplementary Fig. 2a), these results suggest random segregation of the cut arm. It is also possible that in rare cases, where a subset of cells escaped cell synchronisation, Cas9 double stranded breaks happened during late mitosis, resulting in acentric fragments after correct assortment of the chromosome to a daughter cell. Taken together, MnM-seq can accurately and robustly resolve the DNA content of single micronuclei and primary nuclei from the same cell with allelic resolution.

### Profiling drug-induced chromosome mis-segregation

Beside double strand breaks (DSBs) resulting in acentric chromosome arms or absence of canonical centromeres^17–20,39,40^, different mechanisms can cause chromosome mis-segregation. For example, an altered spindle assembly checkpoint (SAC) complex, kinetochore-microtubule attachments or tubulin dynamics can lead to chromosome mis-segregation^12^. We used MnM-seq to assess the effect on chromosome segregation and micronucleation upon pharmacological perturbation of these processes. We exposed RPE-1 cells to three chemically distinct drugs that are commonly used to induce chromosomes to mis-segregated into MN, specifically the microtubule polymerisation inhibitor nocodazole (100 ng/µl) and MPS1 inhibitors NMS-P715 (1000 nM) or reversine (500 nM, Fig. 3a, Supplementary Fig. 5a,6a,8a).

**Fig. 3.**
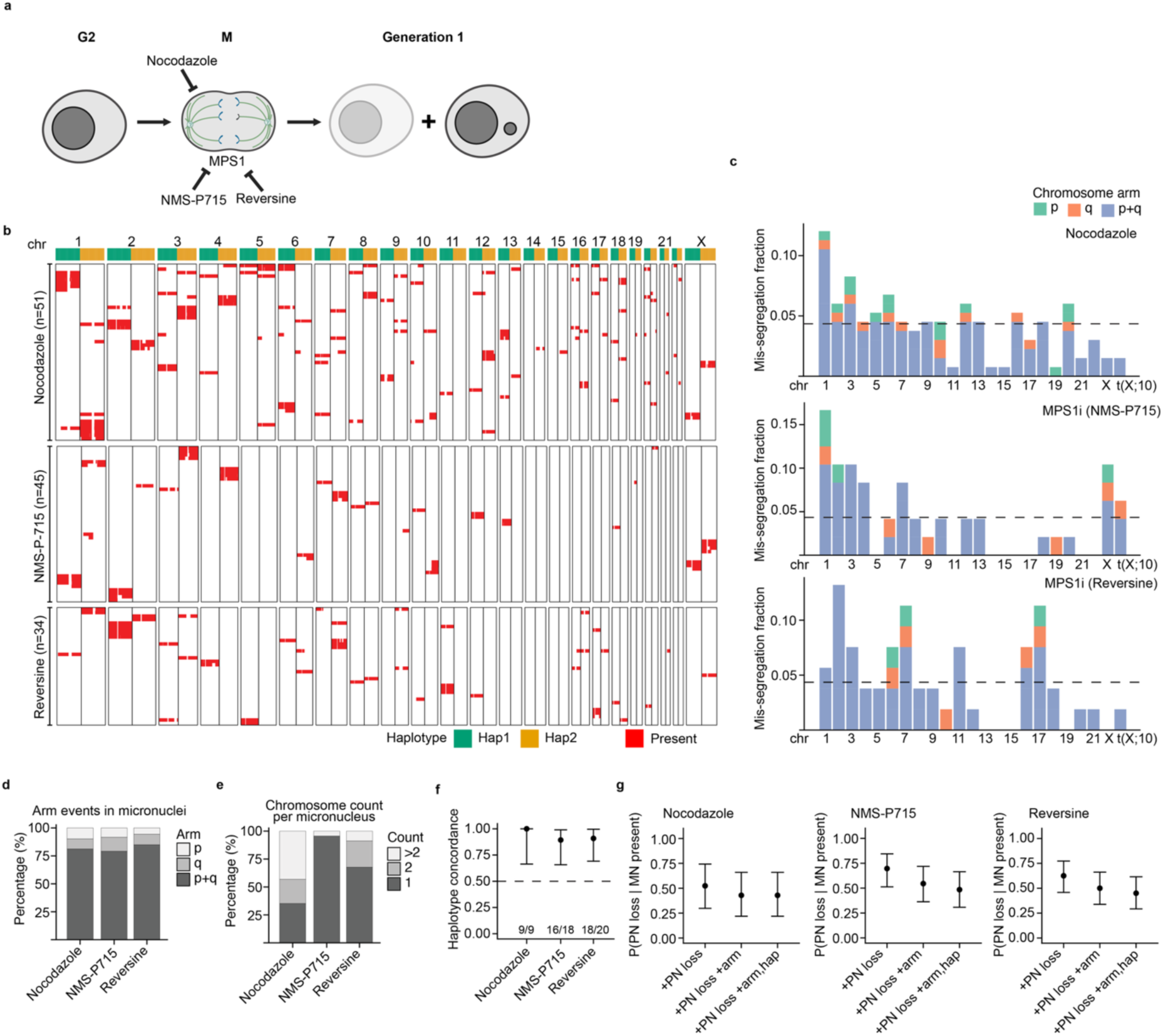
MnM-seq allows for profiling of drug-induced chromosome mis-segregation. a. Experimental design. RPE-1hTERT cells are synchronised using the CDK1 inhibitor (Ro-3306, 9 µM) or nocodazole (100 ng/µl) at G2/M. Cells were released and treated using a MPS1 inhibitor (1 µM NMS-P715 or 0.5 µM reversine). Nocodazole-treated cells were collected by mitotic shake-off. Cells were fixed 18h post release or mitotic shake-off and subjected to MnM-seq. b. Heatmap of mis-segregation events in single micronuclei for samples treated with nocodazole treated samples (upper panel; n=51), NMS-P715 (middle panel; n=45) and reversine (lower panel; n=34). Top annotation: Haplotype. c. Fraction of mis-segregation events pertaining each chromosome of all mis-segregation events, stratified by chromosome and or chromosome arm in single micro nuclei. Top: nocodazole; Middle: NMS-P715, Bottom: reversine. Dashed line indicates random probability of chromosome mis-segregation (1/23 = 0.043). d. Fraction of arm (p/q) or whole chromosome mis-segregations, split by treatment. e. Fraction of the number of fragments deriving from different chromosomes, split by treatment. f. Per cell haplotype concordance for events in which the primary nucleus lost the micronucleated chromosome (fragment) (reciprocal events), split by treatment. Concordance is presented as fraction of these events in which the homolog detected in the micronucleus was lost from the primary nucleus. Dot: observed fraction; Error bars: confidence interval (95% Clopper–Pearson exact). g. Proportion of mis-segregation events in micronuclei, in which the affected chromosome is lost in the corresponding primary nucleus, stratified by events where: the chromosome in the PN matches the MN chromosome (+PN loss), the chromosome and chromosome arm in the PN matches the MN chromosome (+PN loss +arm), the chromosome, arm and haplotype in the PN matches the MN chromosome (+PN loss + arm +hap), split by treatment. Dot: observed fraction; Error bars: confidence interval (95% Clopper–Pearson exact); labels: concordant/total events.

Consistent with previous studies correlating segregation biases with size and physical localisation within the nucleus^31,32^, chromosome 1 was the most frequently mis-segregated chromosome following nocodazole treatment, and was reciprocally also the chromosome most commonly affected in individual primary nuclei (Fig. 3b,c, Supplementary Fig. 5b,c). The majority of micronucleation events involved whole chromosomes rather than arm-level fragments (Fig. 3d). Our data show that both haplotypes were mis-segregated into micronuclei at around 50%, most evident in the most frequently affected chromosomes (chr1, 2, 3), suggesting random chromosome mis-segregation which does not bias a single haplotype (Supplementary Fig. 5d). We next assessed the effects of two distinct MPS1 inhibitors and compared the micronucleation biases. We observe that mis-segregation patterns were distinct between both MPS1 inhibitors and from those seen in cells exposed to nocodazole. Interestingly, in NMS-P715–treated cells, chromosomes 1 and X were most frequently present in micronuclei and lost in primary nuclei, whereas reversine treatment preferentially affected chromosomes 2, 6, 16, and 17, with the latter two rarely present upon NMS-P715 treatment (Fig. 3b,c). Again, both haplotypes were mis-segregated in the most frequently affected chromosomes in micronuclei and primary nuclei (Supplemetary Fig. 6d, 8d). Compared to NMS-P715 treatment, more chromosomes were affected by copy number aberrations in primary nuclei following reversine exposure (Supplementary Fig. 6b,c Supplementary Fig. 8b,c). These results indicate potentially distinct dynamics of chromosome mis-segregation between the different drugs, the mechanistic basis of which warrants further investigation. As observed with nocodazole, mis-segregation predominantly involved whole chromosomes rather than chromosome arms with both MPS1 inhibitors (Fig. 3d). Interestingly, the majority of micronuclei only contained a single chromosomal fragment after MPS1 inhibition, whereas over half of micronuclei contained at least 2 fragments from different chromosomes in nocodazole treated cells (Fig. 3e), suggesting, that both treatments might induce co-mis-segregation via different mechanisms.

As observed following Cas9-cutting, the majority of chromosome fragments in MN were derived from the same haplotype as the chromosome that lost a fragment in the primary nucleus, suggesting that within a cell, the chromosome affected in the primary nucleus is most often also the origin of the MN content (Fig. 3f; Supplementary Fig. 5e,f, 7a,b, 9a,b). However, in contrast to CRISPR Cas9-induced acentric chromosomes, only around 50% of the micronucleated chromosomes were accompanied by a corresponding loss in the primary nucleus. This raises questions about the mechanistic source of causes of such different daughter cell segregation patterns following different perturbations (Fig. 3g, Supplementary Fig. 5g,h, 7c,d, 9c,d). Thus, MNM-seq enables uncovering of previously hidden chromosome mis-segregation patterns in diverse experimental systems.

### MnM-seq recovers micronucleated extrachromosomal DNA (ecDNA)

Extrachromosomal DNA (ecDNA) is a major vehicle for oncogene amplifications in cancer. We and others recently described that ecDNA can mis-segregate into micronuclei^17–20,40^. Micronucleation of ecDNA is increased when cells are exposed to replication stress^17,19,20^. We recently applied MnM-seq to the neuroblastoma cell line TR-14^17^, which contains several structurally distinct ecDNA species (Supplementary Fig.10a). Following replication stress induction using hydroxyurea, micronuclei were enriched for ecDNA (Supplementary Fig.10b), in line with our previous reports^17^. A key property of ecDNA is its circular structure characterised by the presence of one or more breakpoint junctions, depending on the complexity of the amplicon. To assess the ability of MnM-seq to capture the structure of ecDNA in micronuclei, we evaluated the capability of MnM-seq to detect structural rearrangements. To do so, we first combined all single micronuclei *in silico* into a pseudobulk. To showcase its ability to assign a circular origin of the enriched micronuclear sequences, we focused on *MDM2* on ecDNA, one of multiple ecDNA species in this cell line. After applying our previously established circle analysis algorithms^41^ on this pseudobulk, we were able to recover the amplicon with read accumulations throughout the ecDNA and at the breakpoint of the circular junction (Supplementary Fig. 10c,d). This was further confirmed by the presence of junction-supporting split reads (Supplementary Fig.10e), suggesting, that the high level amplifications are indeed of circular origin and highlighting MnM-seq’s ability to recover structural rearrangements in an amplification context.

### MnM-seq profiles micronuclei in liposarcoma

Because current micronucleus profiling methods lack the ability to measure the micronuclear genomic content in patient material, as well as no current approach offers micronucleus profiling linked with tissue spatial information, we adapted MnM-seq to use with fresh frozen tissue. We applied MnM-seq to a dedifferentiated liposarcoma (DDLPS) sample. Liposarcoma is one of the most frequent sarcoma subtypes^42^ and is characterised by a high prevalence of chromothripsis^43,44^, a potential consequence of chromosome transit in a micronucleus^28^. In the majority of cases, DDLPS is characterised by *MDM2* amplification, for example on ring-chromosomes, among other alterations ^45^. We adapted MnM-seq for application in fresh frozen tumour material from a patient with DDLPS, where *MDM2* amplification was confirmed by bulk sequencing and FISH (Supplementary Fig. 11a,b,c). Using the same DDLPS sample, tissue was sectioned onto PEN-membrane, fixed using 4% Paraformaldehyde and immunofluorescence was performed to visualise chromatin, similarly as for the cell lines before. To achieve better resolution and limit false-calling of micronucleus-like structures in tissue, we pre-imaged the sample using confocal microscopy and then recovered the exact imaging positions with coordinate adaptation for micronuclei extraction on the laser-microdissection microscope (Fig. 4a). We were able to recover DNA sequences of samples containing single micronucleus-like structures from the patient tissue, which included whole chromosomes or chromosome arms, indicating successful micronucleus processing (Fig. 4b,c,d, Supplementary Fig. 11d). Compared to drug-induced MN in RPE-1 cells, we observed that the majority of mis-segregations were chromosome arms, suggestive of different mechanisms underlying mitotic error events (Fig. 4e). However larger-size systematic MN profiling in patient samples is required for mechanistic insights. Importantly, MnM-seq on a MN of a DDLPS patient was able to recover *MDM2* amplification on chromosome 12 (Fig. 4c), which was confirmed in the same patient sample using FISH (Fig. 4f). Together, we provide proof-of-principle data for MnM-seq as a new tool for linking tissue morphology/topology and micronucleus profiling, opening a new direction in studying micronucleation genomic biases in different clinical contexts and even in rare phenotypes.

**Fig. 4.**
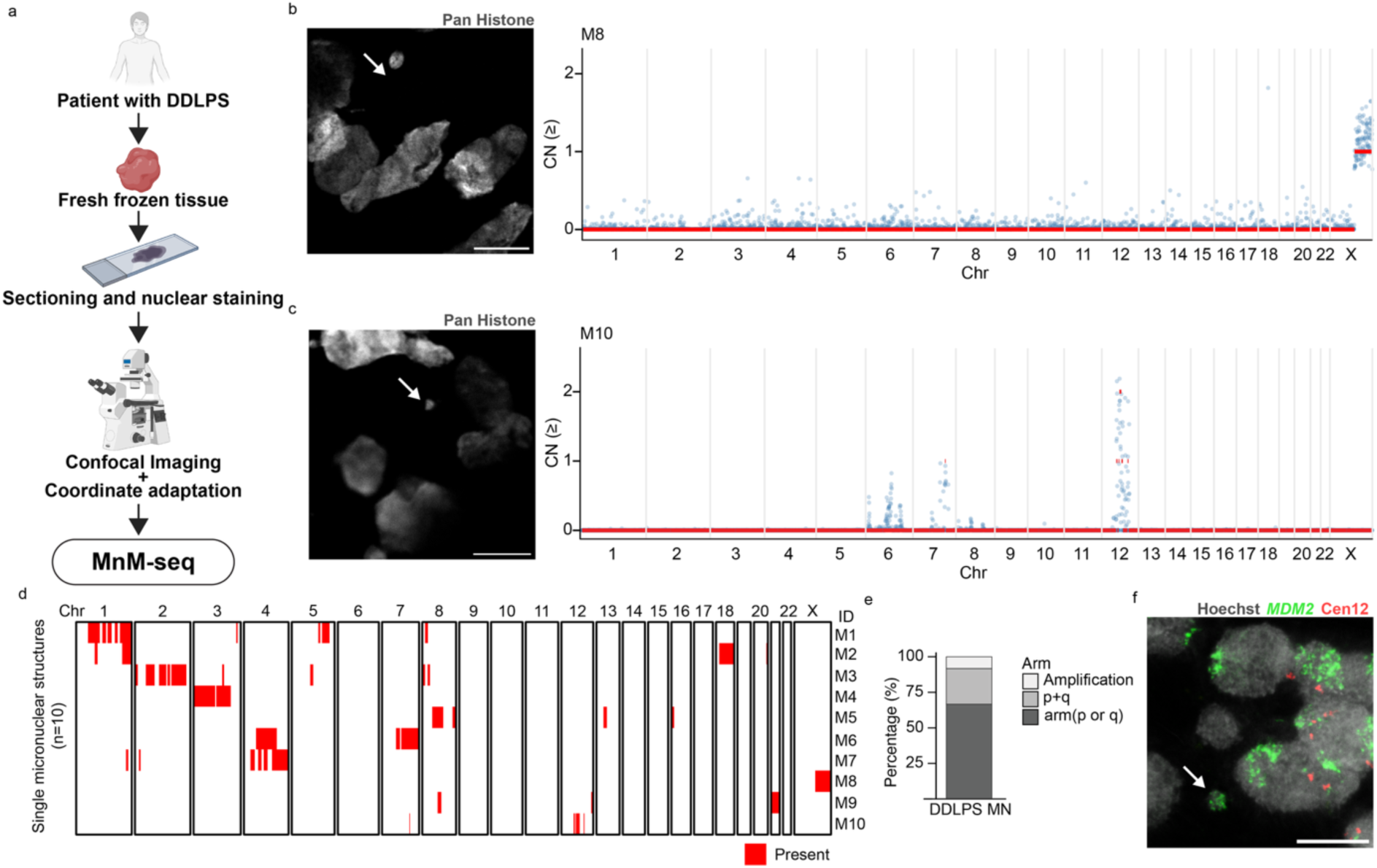
MnM-seq profiles micronuclei in patient tissue of dedifferentiated liposarcoma. a. Experimental design. Fresh-frozen tissue from a patient with dedifferentiated liposarcoma (DDLPS) was sectioned onto membranes and immunofluorescence for chromatin (via anti-pan-Histone) performed. Section was then imaged using confocal imaging and coordinates for potential candidate micronuclei were extrapolated for laser-microdissection and MnM-seq. b. Example of a micronuclear structure sequenced (sample M8). Left: Photomicrograph from confocal imaging showing the micronucleus sequenced (white arrow). Scalebar: 10 µm. Right: Copy number profile. The sample shows inclusion of chrXq. Per bin (500 kb) genomic copy number (dots) and segmentation (line). c. Example of a micronuclear structure sequenced (sample M10). Left: Photomicrograph from confocal imaging showing the micronucleus sequenced (white arrow).Scalebar: 10 µm. Right. Copy number profile. The sample shows inclusion of a segment on chr12. Per bin (500 kb) genomic copy number (dots) and segmentation (line). d. Heatmap of mis-segregation events in single micronuclei in a DDLPS patient (n=10). e. Fraction of amplification, arm (p/q) or whole chromosome mis-segregation events in single MN in DDLPS. f. Photomicrograph for fluorescence in-situ hybridisation for *MDM2* (green) and Cen12 (red) in the same DDLPS patient. White arrow indicates a micronucleus with *MDM2* amplification. Scalebar: 10 µm.

## Discussion

We present MnM-seq, a method for the parallel genomic profiling of micronuclei and their corresponding primary nuclei from fixed single cells. By combining laser-microdissection with whole-genome amplification and next-generation sequencing, MnM-seq enables the systematic characterisation of mis-segregated genomic content at subnuclear resolution, while preserving spatial and cellular context that is lost in approaches relying on bulk or FACS-sorted micronuclei. We demonstrate that MnM-seq recovers haplotype-resolved arm-level copy number events induced by CRISPR-Cas9 targeting, resolves chromosome mis-segregation patterns induced by mechanistically distinct mitotic poisons, detects circular extrachromosomal DNA structures sequestered into micronuclei through recovery of junction-spanning reads and we show proof-of-concept for its application in patient material.

While MnM-seq allows for the paired dissection of micronuclei and primary nuclei, its capture efficiency relies on the successful collection of both structures. Furthermore, laser-microdissection-based nuclei sorting is dependent on the technical characteristics of the laser, such as aperture and accuracy. Especially in cases where two objects are spatially close, it may not be possible to collect both, which could bias the collection towards certain phenotypes. The compatibility of MnM-seq with standard immunofluorescence imaging protocols opens the possibility of coupling genomic profiling with phenotypic readout. Currently, MnM-seq still requires human identification of target structures, limiting its throughput. This could be improved in the future, by integrating high-content imaging with automated image analysis and automated collection to allow for fast and unbiased profiling of cells, enabling linking the genomic content of subnuclear structures to specific or rare phenotypes. Furthermore, because MnM-seq relies on a polymerase without proofreading function during whole-genome amplification, the investigation of certain mutational processes in micronuclei, for example single-nucleotide variants, may be limited, a trade-off for its compatibility with fixation.

Importantly, beyond cell line models, MnM-seq workflow can be applied in patient-derived material. There are no current methods to systematically profile the genetic content of micronuclei in patient tissue at the single cell level. Linking micronuclei profiling with tissue spatial information provided by MnM-seq is a powerful new direction to dissect clinically relevant consequences of chromosome mis-segregation and mechanisms of CIN in cancer. By preserving spatial context, MnM-seq enables the study of tumour heterogeneity, clonal evolution and spatial patterns of CIN. Ongoing development of nuclear segmentation tools and current progress in machine-learning assisted digital pathology can provide the framework to adapt MnM-seq in high-scale patient cohort analysis, potentially providing a wealth of valuable data for patient stratification as well as informing on clinically-relevant mechanisms of chromosome segregation. Thus, MnM-seq offers a versatile and sensitive platform for interrogating the genomic identity of nuclear atypias across diverse biological and disease contexts.

## Methods

### Cell culture

RPE-1 hTERT cells were cultured in DMEM (Gibco) supplemented with 10% FBS (Thermo Fisher) and 1% penicillin/streptomycin (Gibco). Cells were grown at 37 °C with 5% CO2 atmosphere and 100% humidity and were tested for Mycoplasma sp. using the MycoAlert system (Lonza).

### Cas9-targeting

All allelic chr5q experiments were performed as in ref^39^. sgRNAs (G*G*A*AGUGGUCCCGUCCAAAA; *2’-O-Methyl bases with phosphorothioate linkages) were taken from ref^39^ and synthesized using the TrueGuide Synthetic gRNA platform (Thermo Fisher). RNP complexes were prepared as following: 187.5 ng of sgRNA, 0.75 µg of Cas9 (TrueCut Cas9 v2, Invitrogen) were mixed with 50 µL Opti-MEM and 3 µL PLUS reagent. 50 µL Opti-MEM and 3 µL Lipofectamine CRISPRMax were incubated for 1 min in a second tube and added to the Cas9 mix and incubated for 10 min.

15000 RPE-1 hTERT cells were directly plated on PEN-membrane slides in media. Cells were synchronised to G1/S by serum starvation. 20h post seeding, cells were washed 3x with pre-warmed 1x PBS and media was replaced with DMEM supplemented with 0.1% FBS and 1% penicillin/streptomycin. Serum-starved cells were released after 24h by replacement with DMEM supplemented with 10% FBS and 1% penicillin/streptomycin. 22 h after release from serum-starvation block, cells were transfected with the RNP complexes and fixed for MnM-seq 22 h post-transfection.

### Generation of drug-induced micronuclei

For nocodazole treatment, RPE-1 hTERT cells were grown in log-phase and treated with 100 ng/µL nocodazole (Sigma, M1404) for 6h. Arrested cells were collected by mitotic shake-off and washed 5 times with 1X PBS. 80.000 cells were directly seeded on PEN-membrane slides. Cells were fixed 18h after mitotic shake-off and subjected to MnM-seq.

For MPS1 inhibition via reversine (Sigma, R3904) or NMS-P715 (Sigma, 475949), RPE-1 hTERT cells were grown in log-phase. 45.000 cells were seeded directly onto PEN-membrane slides. To synchronise the cells at G2/M, cells were treated with 9 µM of the CDK1 inhibitor Ro-3306 (Medchem Express, 872573-93-8) for 18h. Arrested cells were released by 7 washes with pre-warmed media. Cells were subsequently treated with either 0.5 µM reversine or 1 µM NMS-P715. MPS1 inhibitor treated cells were fixed 20h post-release and subjected to MnM-seq.

### MnM-seq

Cells are directly seeded and grown on PEN-membrane metal frame slides (Leica, 11600289). Immediately before seeding, membrane slides are UV-treated for 30 min to increase adherence of cells or tissue sections.

### Indirect immunofluorescence staining

Cells on membrane slides were fixed in 4% Paraformaldehyde (PFA) (Electron Microscopy Sciences) in 1X PHEM buffer for 10 min at room temperature. Following fixation, PFA was quenched by 3 washes with 125 mM glycine in 1X PHEM for 10 min. Fixed cells were permeabilised with 0.5% Triton-X100 (Sigma-Aldrich) in 1X PHEM for 10 minutes and washed for 5 min in 1X PHEM. Cells were blocked in blocking buffer consisting of 5% FBS, 0.1% Tween-20 (Bio-Rad) in 1X PHEM for 30 min. Samples were incubated overnight with mouse anti-pan histone H11-4 antibody (1:500; Merck, MAB3422) in blocking buffer at 4°C. Slides were subsequently washed 3 times with 1X PHEM supplemented with 0.1% Tween-20 for 10 minutes, followed by secondary antibody incubation with Alexa555 (1:1000; Invitrogen, A-31570) or Alexa488 anti-mouse secondary antibody (1:1000; Invitrogen, A-11001). Samples were washed 3 times with 1X PHEM supplemented with 0.1% Tween-20 for 10 minutes and stored in 1X PHEM at 4°C protected from light until laser-microdissection for a maximum of 3 days.

### Laser-microdissection-directed sorting of primary nuclei and micronuclei

Slides were washed with distilled water for 10 seconds to remove all salts from the 1X PHEM buffer. Slides were dried for 30 minutes in a laminar flow hood protected from direct light. Before laser-microdissection, collection strips were UV-treated for 30 min in an UV crosslinker.

Samples were dissected on a Leica LMD7 microscope. First, nuclei, stained for histones, were visualised using the LMD-BGR filtercube. We manually identified cells with micronuclei at 60x magnification. To sort (micro-) nuclei for subsequent sequencing, a cutting mask was first drawn around the micronuclear compartment. For samples, where the corresponding primary nucleus was also collected, a second cutting mask was drawn around the primary nucleus. The spatially nearest primary nucleus was assigned to the micronucleus. In cases of similar distances to 2 primary nuclei, only one was selected. For pairs, we first collected the micronuclear fraction before collecting the primary nucleus to avoid any damage of the micronuclear fraction caused by the laser. (Micro-) nuclei were collected into adhesive PCR caps (MicroDissect GmbH, MDCA8W1K20) and were stored at -20°C until whole genome amplification.

### Whole genome amplification and library preparation

To amplify DNA from micronuclear and nuclear amounts of starting material, we adapted the whole genome amplification from Genome Architecture Mapping^37^, which is based on Multiple Annealing and Looping Based Amplification Cycles (MALBAC). First, (micro-) nuclei were lysed in 10 µL of lysis buffer (20 mM Tris-HCl, pH 8; 1.4 mM EDTA, pH 8, 560 mM Guanidinium-HCl; 5% Tween 20; 0.5% Triton-X100) supplemented with 0.01125 AU Qiagen Protease (Qiagen, 19157) for 24h at 60 °C and lysate collected into a 96 well plate (Biozym). Protease was then inactivated by incubation at 75 °C for 25 min and 80 °C for 5 min in a Thermocycler (Eppendorf). 40 µL of linear amplification buffer (final concentration: 1X Thermo Pol Buffer, 200 µM dNTPs, 2 mM MgSO4, 0.5 µM 7N-primer (5’-GTG AGT GAT GGT TGA GGT AGT GTG GAG NNN NNN N-3’), 2 U/reaction Deepvent exo-) was added to each well and DNA was amplified with following program: 95 °C × 5 min; 4 °C × 50 s, 10 °C × 50 s, 20 °C × 50 s, 30 °C × 50 s, 40 °C × 45 s, 50 °C × 45 s, 65 °C × 4 min, 95 °C × 20 s, 58 °C × 20s (11x); 4 °C. 20 µL of exponential amplification buffer (final concentration: 1X Thermo Pol Buffer, 200 µM dNTPs, 2mM MgSO4, 0.4 µM COM-primer (5’-GTG AGT GAT GGT TGA GGT AGT GTG GAG-3’), 2U/reaction Deepvent exo-) was then added and amplified using following program: 95 °C × 3min; 95 °C × 20 s, 58 °C × 30 s, 72 °C × 3 min (27x); 72 °C × 5 min, 4 °C. Sequencing libraries were produced with the NEBNext Ultra II FS kit (New England Biolabs, E7805) and NEBNext Multiplex Oligos for Illumina kits (New England Biolabs, E6440S, E6442S, E6444S, E6446S) following the manufacturer’s instructions with reduced volumes (1/4). Libraries were sequenced on the NovaSeq X platform in paired-end mode.

### Mapping

Reads were quality and adapter-trimmed with Trim Galore (v0.6.10) and aligned using BWA-MEM (v0.7.18) to the human reference assembly GRCh38 with default parameters. Aligned reads were deduplicated using Picard (v3.3.0) MarkDuplicates.

### Copy number profiling and phasing of RPE-1 data

Copy number profiles were computed similarly to ref^17^ with addition of haplotype phasing. Coverage was computed similarly to CNVkit using a custom python script and the Pysam API (https://github.com/pysam-developers/pysam). The genome was tiled into 500 kb bins and per bin coverages were computed, summed up and divided by bin size to get a per bin mean coverage, which was further log2-transformed. To phase reads for RPE-1 sequencing data, we used the haplotype solution vcf file from ref^46^. Aligned reads were assigned a haplotype using whatshap haplotag with parameters --ignore-read-groups --skip-missing-contigs and the haplotype vcf file as input. For each bin, the proportion of each haplotype was derived by dividing the number of reads assigned to each haplotype by the total number of reads with phasing information per bin. Copy number segmentation was performed similarly to ref^47^.

Only canonical chromosomes (chr1-22 and chrX) were retained for analysis. First, GC content per bin was computed from the hg38 reference using the BSgenome.Hsapiens.UCSC.hg38 R package. Bins overlapping centromeric/telomeric regions and ENCODE DAC blacklisted regions were excluded.

Log2 coverages were corrected for GC bias by LOESS regression using the loess function from the stats R-package with a smoothing span of 0.5. Corrected profiles were median-centered on autosomal bins. For highly aneuploid cells (>5 chromosomes affected), only autosomes with balanced allelic representation, thus having a median haplotype proportion between 0.4 and 0.6 were used for centring. Because micronuclei only contain a subset of the genome, profiles were instead centred on the maximum arm-level median coverage. Haplotype-specific coverages were obtained by multiplication using the per-bin haplotype proportions, normalised by the genome-wide median haplotype fraction across autosomes. Segmentation was performed by an iterative running-mean smoothing procedure for each haplotype separately: at each iteration, every bin was replaced by the rounded mean of its five-bin window. The procedure was repeated until the profile converged or after 100 iterations. Copy numbers were obtained by rounding to the nearest integer. In case of near tetraploid cells where the median per arm haplotype coverage fell into a half integer state +/- 0.2, samples were re-segmented with rounding to half-integer states scaled by a factor of 2 after manual inspection. Any consecutive region with fewer bins than the smoothing window was left uncalled and segments shorter than the window size were merged into the preceding segment. Haplotype specific copy number profiles were then visualised separately.

Arm-level copy number aberrations were called per sample, chromosome and haplotype. First, each bin was assigned a copy number state from above and the fraction of bins per chromosome arm and haplotype of all informative bins of the respective phased arm was calculated for each sample. For primary nuclei all copy number states above 1 were scored as gain and below 1 as loss. In micronuclei any copy number state above 0 was classified as present. An arm was called if at least 50% of all informative bins were classified as loss or gain. A whole chromosome event was called if both arms had the same state. Any aberration with less than 50% of the respective bins covered was classified as a focal event and excluded from the analysis. For all acrocentric chromosomes (chr13, chr14, chr15, chr21 and chr22), all aberrations were reclassified as whole chromosome events, since the p arms don’t carry enough bins. RPE-1 cells carry a translocation between chrX and chr10, which was handled explicitly: if a sample carries a concordant gain or concordant loss of the q or pq arm of chrX on haplotype 1 and chr10q on haplotype 2, this event is merged into a single chrX_10 (t(X;10)) event. Clonal chr12 trisomy was also excluded from quantification.

### Copy number profiling of liposarcoma data

Copy number profiling was performed similarly as described above without haplotype phasing. For liposarcoma bulk data, the coverage was GC-corrected, median-centred and log2 transformed as before. Segmentation was performed using circular binary segmentation as implemented in DNAcopy and smooth.CNA function was run followed by segment with parameters: undo.splits = “sdundo” and undo.SD = 1.5.

Single micronuclei were segmented similarly to above with some modifications. Segmentation was performed on linear scale ratios. Outlier bins were defined as 99.9^th^ percentile of all values. Centring was performed on the maximum arm-level medians. After manual inspection, the sample with *MDM2* amplification was manually centred on the 90th percentile of the chr12 log2 values instead.

### Preparation of fresh frozen tissue for MnM-seq

9 micron sections were directly cut onto PEN-membrane metal frame slides (Leica, 11600289) using a Leica CM3050S cryostat. Sections were dried for 30 min at room temperature before being rehydrated for 5 min in 1X PBS. Sections were then fixed with 4% Paraformaldehyde for 10 minutes and subsequently quenched with 125 mM glycine in 1X PBS for a total of 30 minutes with buffer exchanges every 10 minutes. Sections were blocked for 1h in 3% BSA, 0.1% Tween-20 in 1X PBS and incubated overnight with mouse anti-pan histone H11-4 antibody (1:500; Merck, MAB3422) in blocking buffer at 4°C. Slides were subsequently washed 3 times with 1X PBS supplemented with 0.1% Tween-20 for 10 minutes, followed by secondary antibody incubation with Alexa555 (1:1000; Invitrogen, A-31570). Slides were then washed 3 times with 1X PBS supplemented with 0.1% Tween-20 for 10 minutes again. Sections were then washed with double-distilled water for 10 seconds, before being dried for 10 min in a laminar flow hood protected from the dark. Sections were then mounted with mounting media (Prolong Diamond, Invitrogen).

### Confocal imaging of fresh frozen tissue and coordinate adaptation for MnM-seq

Images were taken on a Leica Stellaris 8 confocal microscope using a HC PL APO CS2 63×/1.40 oil objective lens. Micronuclei were identified and curated manually. Potential micronuclei were placed exactly in the centre of the field of view. For coordinate adaptation, 3 reference points were manually drawn on the slide and images using the trans-PMT channel were taken. Coordinate adaptation was performed using a custom python script. Stage coordinates of each reference point and micronucleus were read in using the liffile package (10.5281/zenodo.14740657) and were converted to a LMD7 compatible XML format using the py-lmd package^48^.

### Micronucleus isolation from tissue

The coverslip was loosened by incubation in 1X PBS at 37°C in a shaking waterbath for 1h. The coverslip was carefully removed and the section was washed 3x in 1X PBS before a with double-distilled water for 10 seconds. The section was dried in a laminar flow hood and subjected to laser-microdissection. Previously imaged structures of interest were loaded into the LMD7 controlling software (V.8.3.0.08259) and samples were collected as described above.

### Fluorescence in situ hybridisation

10 micron sections were directly cut onto glass slides using a Leica CM3050S cryostat. Sections were dried for 1h at room temperature. Tissue sections were then rehydrated with 1X PBS for 15 minutes and FISH was performed as described before^17^. First, sections were digested in pepsin solution for 10 minutes at 37C and subsequently washed with 0.5x SSC for 5 min. Sections were then dehydrated by consecutive washes with ice-cold 70%, 90% and 100% ethanol for 3 minutes and dried for 5 minutes at room temperature. 10 µL ZytoLight SPEC MDM2/CEN 12 Dual Color Probe (Zytovision) was added onto the tissue section, coverslipped and sealed with rubber cement. DNA was denatured at 72°C for 5 minutes followed by an overnight incubation at 37°C in a Thermobrite slide hybridisation system (Abbott). After coverslip removal, sections were washed with 2×SSC supplemented with 0.1 % IGEPAL for 5 minutes at room temperature, followed by washing in 0.4× SSC supplemented with 0.3% IGEPAL for 3 minutes at 60°C and 2× SSC supplemented with 0.1 % IGEPAL for 3 minutes at room temperature. Nuclei were counterstained with Hoechst 33342 (10 µM, Thermo Fisher) for 10 minutes in 1X PBS and washed 3 times with 1X PBS supplemented with 0.1% Tween-20 for 10 minutes. A coverslip was mounted onto the tissue section using mounting media (Prolong Glass, Thermo Fisher). Images were acquired on a Leica Stellaris 8 confocal microscope using an HC PL APO CS2 63×/1.40 oil objective lens.

## Data availability

Sequencing data produced in this study will be deposited in the European Nucleotide Archive (https://www.ebi.ac.uk/ena/browser/submit). The data that support the findings of this study are available from the corresponding author upon request.

## Code availability

Scripts for data analysis within the scope of this publication will be available under github.com/henssen-lab/MnMseq.

## Author Contributions

R.X. and A.K. contributed to the study design and collection and interpretation of the data. R.X. analysed the data. L.B., N.P., M.P., S.H. performed experiments and reviewed this manuscript. F.D. and A.F. provided clinical data and material. R.X., A.K., S.H. and A.P. established and provided essential methods. R.X., S.P. and A.G.H. wrote the manuscript, to which all authors contributed. S.P. and A.G.H. equally supervised the overall study design.

## Acknowledgements

We thank all patients and their families for their participation and contributions to this study. We thank the German Cancer Consortium (DKTK) for enabling the soft tissue sarcoma biobank (ZeBanC) of the Charité-Universitätsmedizin Berlin and Berlin Institute of Health (BIH). This work was delivered as part of the eDyNAmiC team supported by the Cancer Grand Challenges partnership funded by Cancer Research UK CGCATF-2021/100017 (to A.G.H.). National Cancer Institute awards included OT2CA278644 (to A.G.H.). A.G.H. was supported by the Deutsche Krebshilfe (German Cancer Aid) Mildred Scheel Professorship program (70114107). Funding was also provided by the European Research Council (ERC) under the European Union’s Horizon 2020 research and innovation programme (grant agreement number 949172) and was supported by Cancer Research UK and the National Institutes of Health (NIH) (398299703, the eDynamic Cancer Grand Challenge). Support was also provided by the Deutsche Forschungsgemeinschaft (DFG, German Research Foundation) within the Collaborative Research Center CRC1588, project number 493872418. R.X. was supported by the DFG-funded Research Training Group (RTG) 2424/CompCancer, project number 377984878. Work in the S.P. lab is supported by the European Research Council (ERC) Starting grant (“MitErrA”, project number 101117186) and core funding by the Institute of Molecular Biology (IMB, Mainz).

