## Supplementary Figures for "Chromosome mis-segregation biases revealed by Micronucleus and same-cell Main nucleus genome analysis (MnM-Seq)"

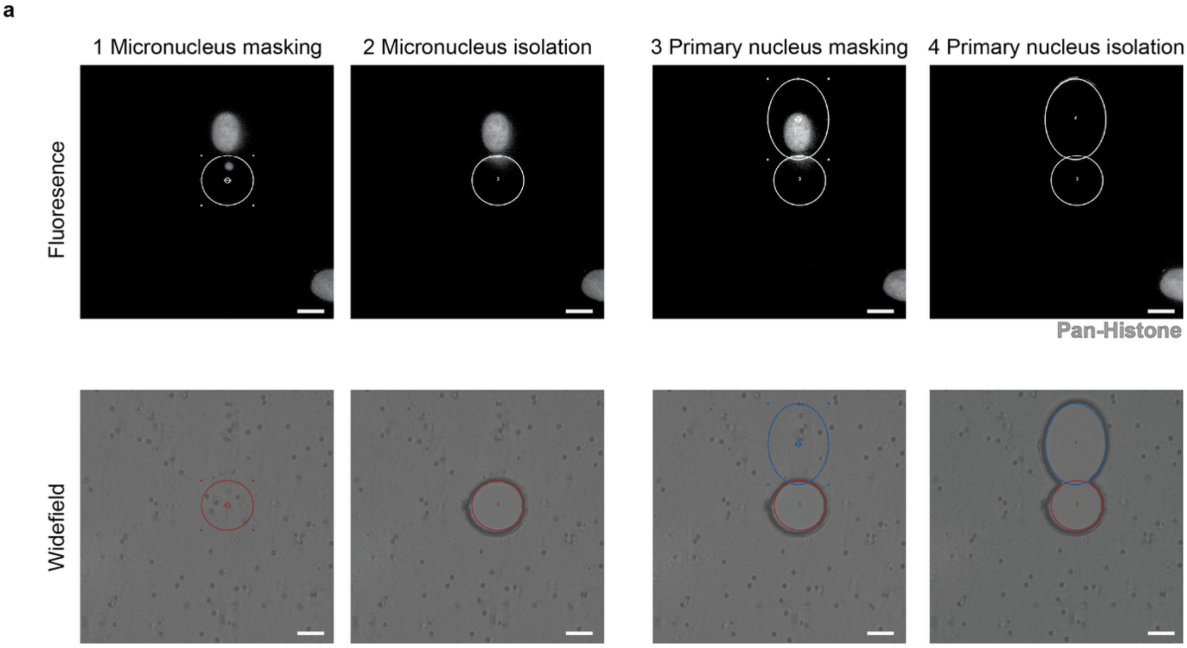


**Supplementary Fig. 1. Microdissection workflow for MnM-seq.**

a. Micronuclei are first identified and masked before their isolation. After isolation, the primary nucleus is masked and isolated. Upper panel: Fluorescence view (using the Leica LMD7 BGR filter cube). Bottom panel: Widefield view.

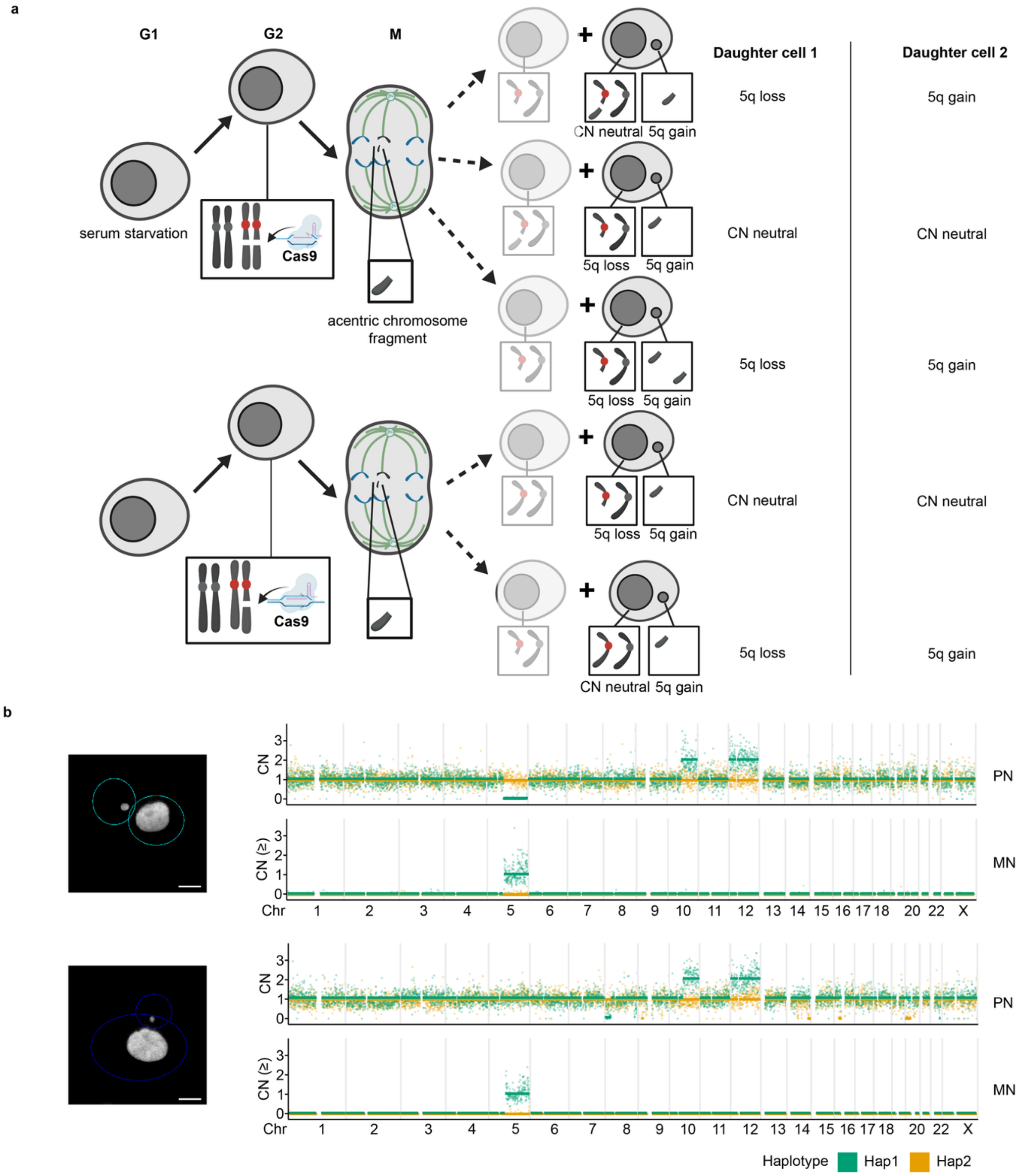


**Supplementary Fig. 2 MnM-seq detects CRISPR-Cas9-induced chr5q-mis-segregations.**

a. Potential segregation outcomes for both daughter cells in Fig. 2a is shown. Total copy number (of a PN+MN) of the potential outcomes are shown (right panel).

b. Left: Photomicrograph of a primary nucleus and corresponding micronucleus before laser-microdissection from Fig. 2b. Lines show masks for laser-directed cutting. Scalebar: 10 µm.

Right: Genome-wide copy number profiles of the micronucleus/primary nucleus pair from Fig. 2b. Per bin (500 kb) genomic copy number (dots) and segmentation (lines), stratified by haplotype (green: hap1; yellow: hap2), are shown.

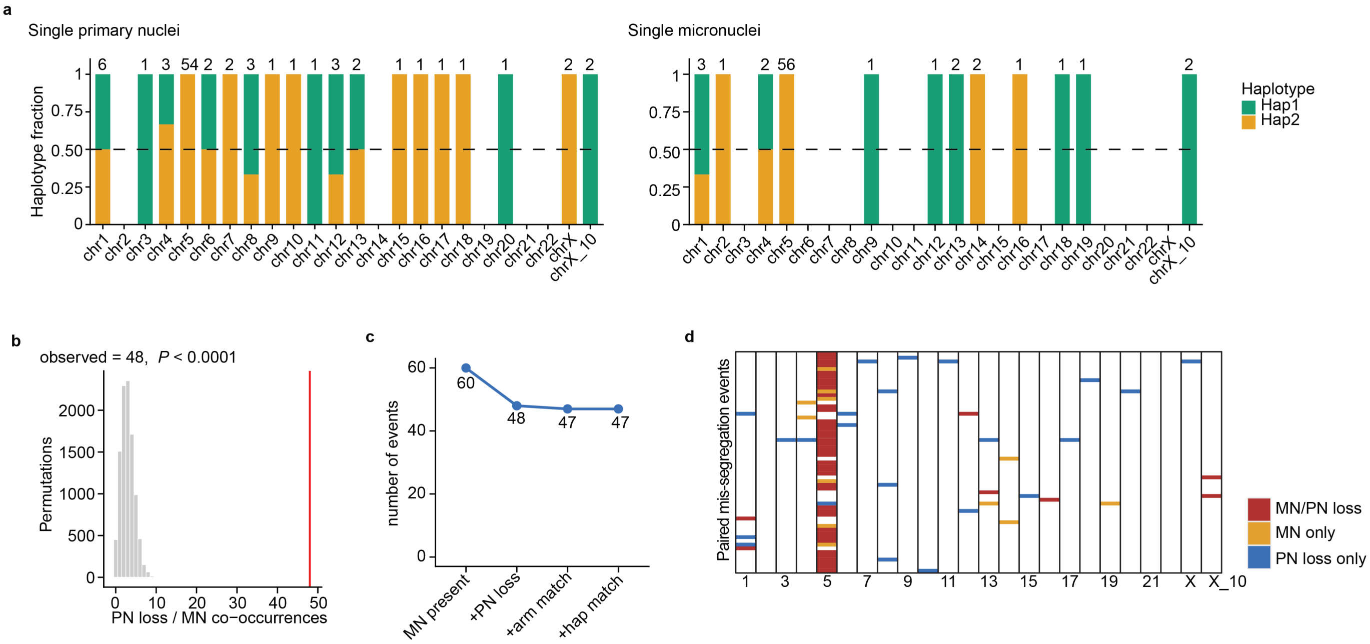


**Supplementary Fig. 3 MnM-seq allows for haplotype and micronucleus/primary nucleus pairs profiling after CRISPR-Cas9-induced chr5q mis-segregations.**

a. Fraction of haplotype for mis-segregated chromosomes in single primary nuclei (left) and single micronuclei (right). Number of events profiled is shown above each bar.

b. Chromosome loss from the primary nucleus and micronuclear content co-occur more often than expected by chance in paired data. Primary-nucleus loss / micronucleus co-occurrence counts across 10,000 permutations. One-sided permutation test.

c. Number of micronucleated chromosomes (MN present), number of events in which these were lost in the primary nucleus (+PN loss), number of events where these match on chromosome arm level (+arm match) and number of events in these match on haplotype level (+hap match) after Cas9-cutting of chr5.

d. Heatmap showing chromosomal location of events where a chromosome is lost in the primary nucleus and present in the micronucleus (red), only present in the micronucleus (yellow) or only lost in the primary nucleus (blue) in micronucleus/primary nucleus pairs.

**a**

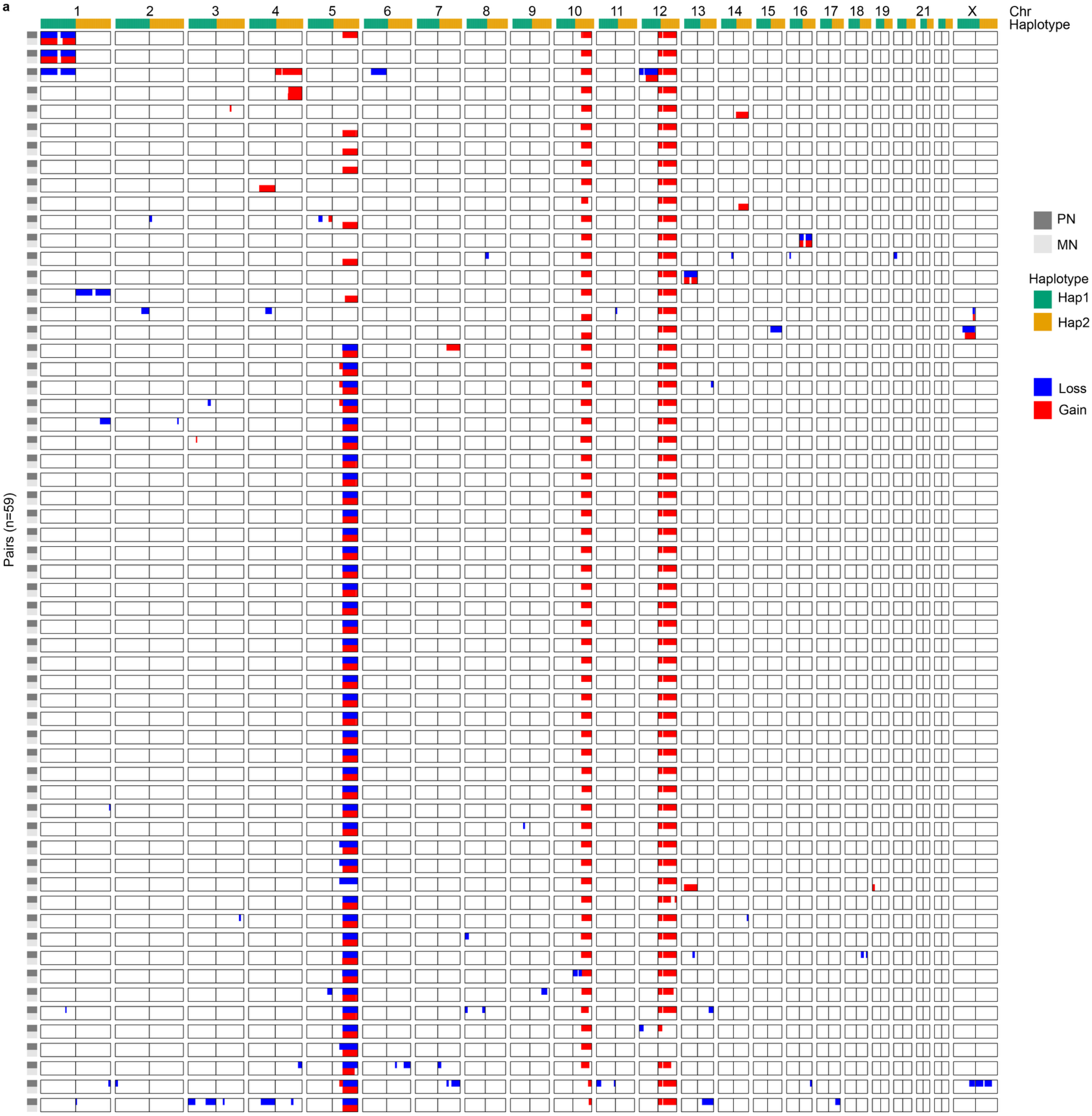


**Supplementary Fig. 4 Paired profiling of primary nuclei and their corresponding micronuclei after Cas9-cutting of chr5q.**

a. Heatmap of mis-segregation events in single micronuclei and their corresponding primary nuclei (n = 59 pairs). Top annotation: Haplotype. Left annotation: Primary nucleus/micronucleus. Colours indicate gain (red) and loss (blue) events.

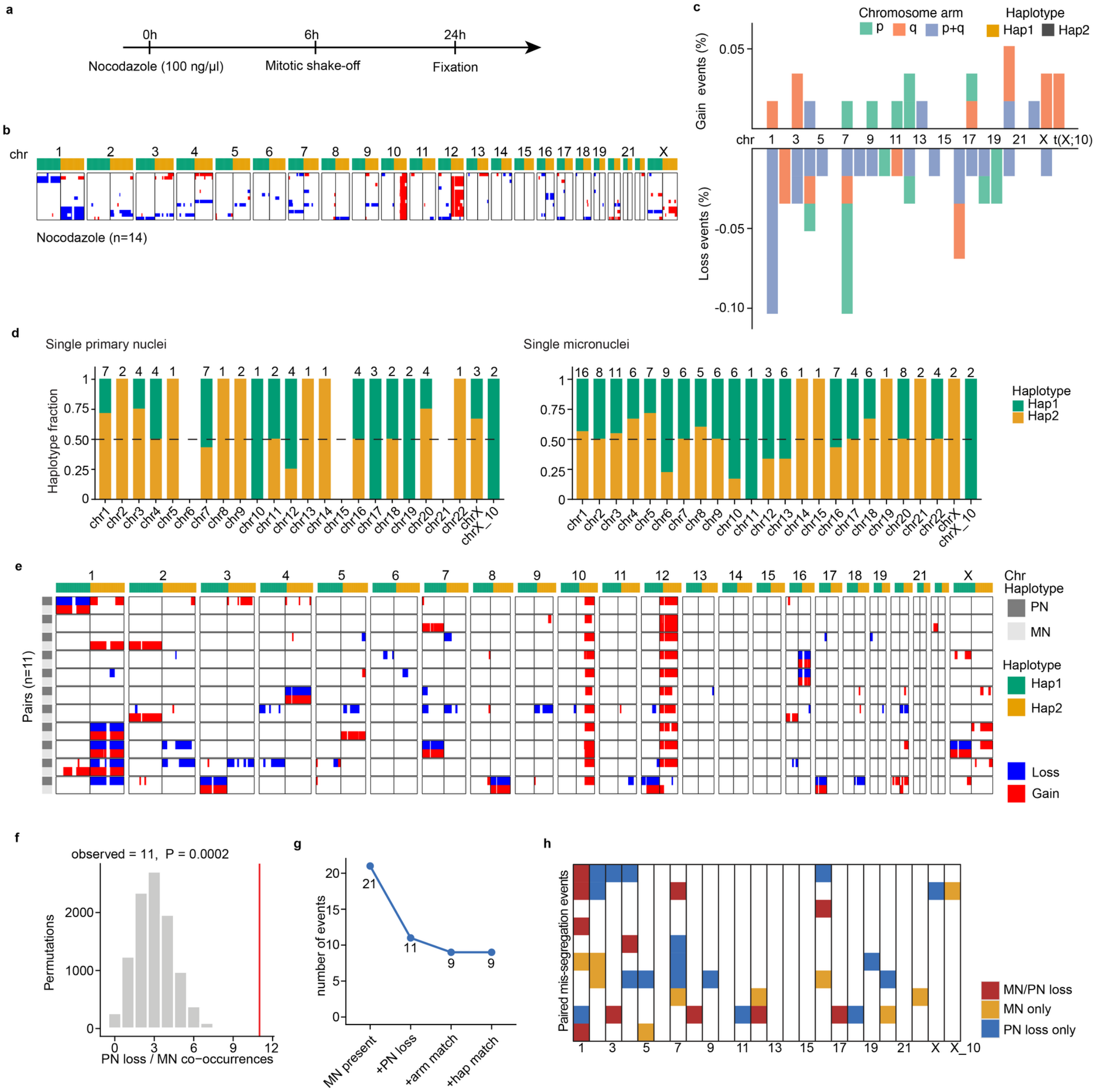


**Supplementary Fig. 5 Profiling of primary nuclei and their corresponding micronuclei after nocodazole treatment.**

a. Experimental design.

b. Heatmap of mis-segregation events in single primary nuclei for samples treated with nocodazole (n=14). Top annotation: Haplotype. Colour indicate gain (red) and loss (blue) events.

c. Fraction of mis-segregation events pertaining to each chromosome of all mis-segregation events in primary nuclei after treatment with nocodazole, stratified by chromosome and/or chromosome arm. Top: Fraction of events gained in primary nuclei. Bottom: fraction of events lost in primary nuclei.

d. Fraction of haplotype for mis-segregated chromosomes in single primary nuclei (left) and single micronuclei (right). Number of events profiled is shown above each bar.

e. Heatmap of mis-segregation events in single micronuclei and their corresponding primary nuclei (n = 11 pairs) after nocodazole treatment. Top annotation: Haplotype. Left annotation: Primary nucleus/ micronucleus. Colours indicate gain (red) and loss (blue) events.

f. Chromosome loss from the primary nucleus and micronuclear content co-occur more often than expected by chance in paired data from nocodazole treated samples. Primary-nucleus loss / micronucleus co-occurrence counts across 10,000 permutations. One-sided permutation test.

g. Number of micronucleated chromosomes (MN present), number of events in which these were lost in the primary nucleus (+PN loss), number of events where these match on chromosome arm level (+arm match) and number of events in these match on haplotype level (+hap match) after nocodazole treatment.

h. Heatmap showing chromosomal location of events where a chromosome is lost in the primary nucleus and present in the micronucleus (red), only present in the micronucleus (yellow) or only lost in the primary nucleus (blue) in micronucleus/primary nucleus pairs, after nocodazole treatment.

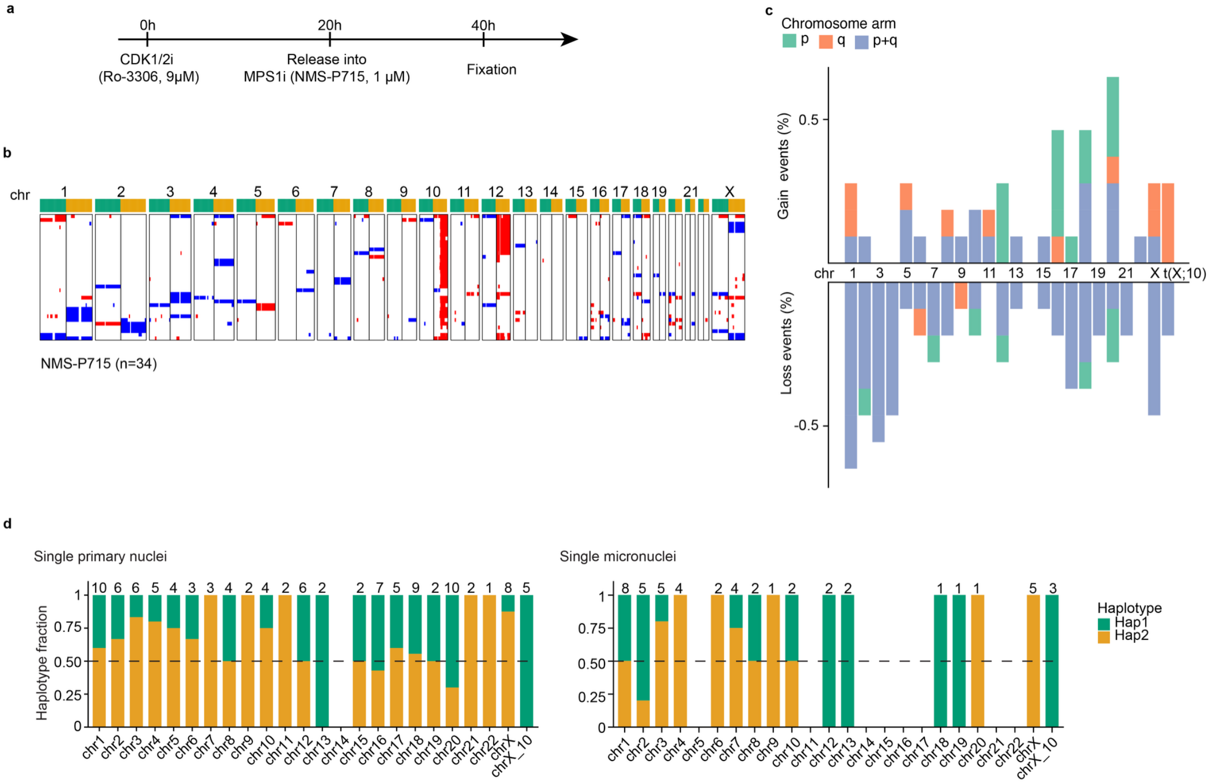


**Supplementary Fig. 6 Profiling of mis-segregation events after MPS1 inhibitor treatment using NMS-P715.**

a. Experimental design.

b. Heatmap of mis-segregation events in single primary nuclei for samples treated with NMS-P715 (n=34). Top annotation: Haplotype. Colours indicate gain (red) and loss (blue) events.

c. Fraction of mis-segregation events pertaining to each chromosome of all mis-segregation events in primary nuclei after treatment with NMS-P715, stratified by chromosome and/or chromosome arm. Top: Fraction of events gained in primary nuclei. Bottom: fraction of events lost in primary nuclei.

d. Fraction of haplotype for mis-segregated chromosomes in single primary nuclei (left) and single micronuclei (right) after NMS-P715 treatment. Number of events profiled is shown above each bar.

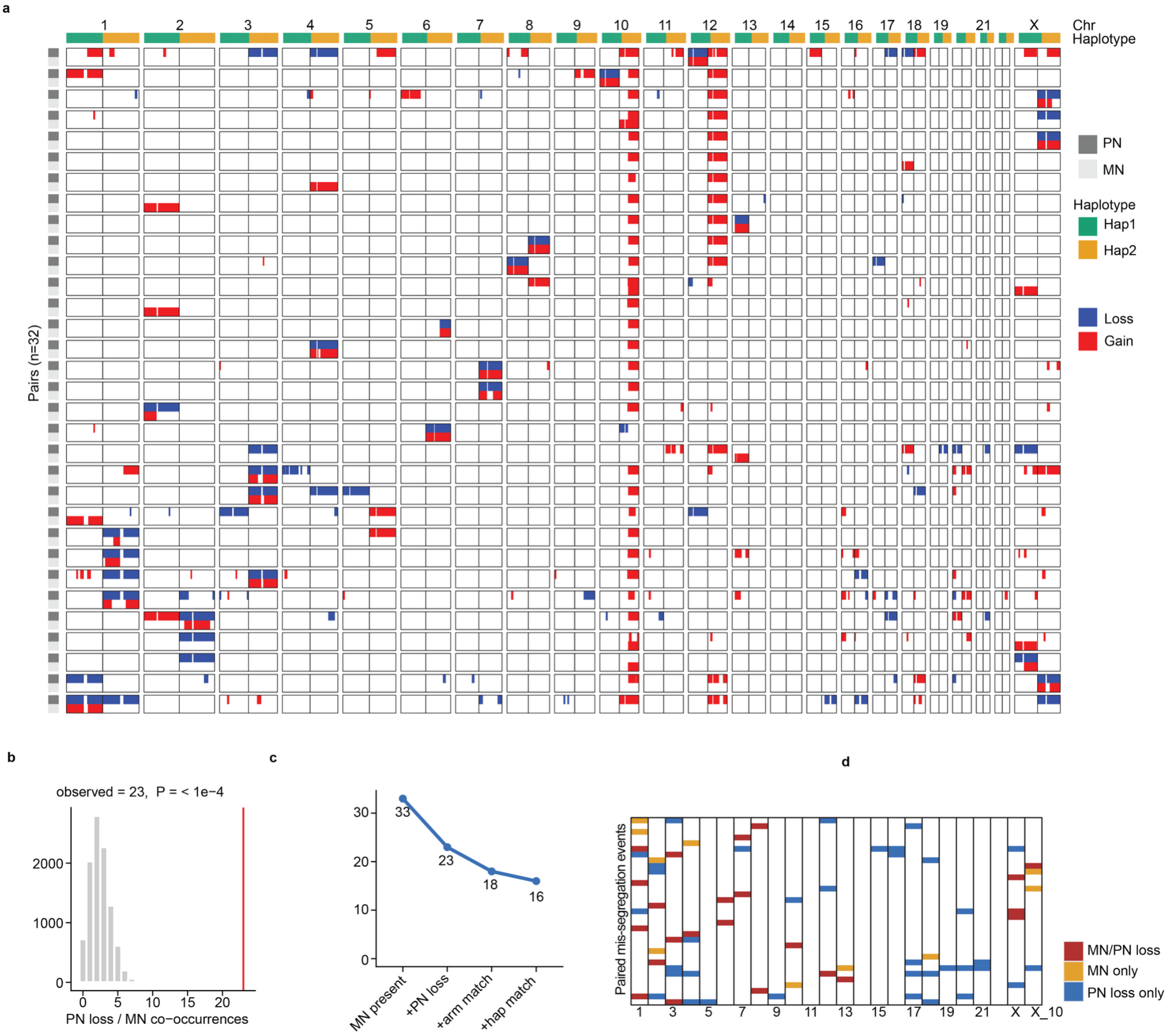



**Supplementary Fig. 7 Profiling of primary nuclei and their corresponding micronuclei after NMS-P715 treatment.**

a. Heatmap of mis-segregation events in single micronuclei and their corresponding primary nuclei (n = 32 pairs) after NMS-P715 treatment. Top annotation: Haplotype. Left annotation: Primary nucleus/ micronucleus. Colours indicate gain (red) and loss (blue) events.

b. Chromosome loss from the primary nucleus and micronuclear content co-occur more often than expected by chance in paired data from NMS-P715 treated samples. Primary-nucleus loss / micronucleus co-occurrence counts across 10,000 permutations. One-sided permutation test.

c. Number of micronucleated chromosomes (MN present), number of events in which these were lost in the primary nucleus (+PN loss), number of events where these match on chromosome arm level (+arm match) and number of events in these match on haplotype level (+hap match) after NMS-P715 treatment.

d. Heatmap showing chromosomal location of events where a chromosome is lost in the primary nucleus and present in the micronucleus (red), only present in the micronucleus (yellow) or only lost in the primary nucleus (blue) in micronucleus/primary nucleus pairs, after NMS-P715 treatment.

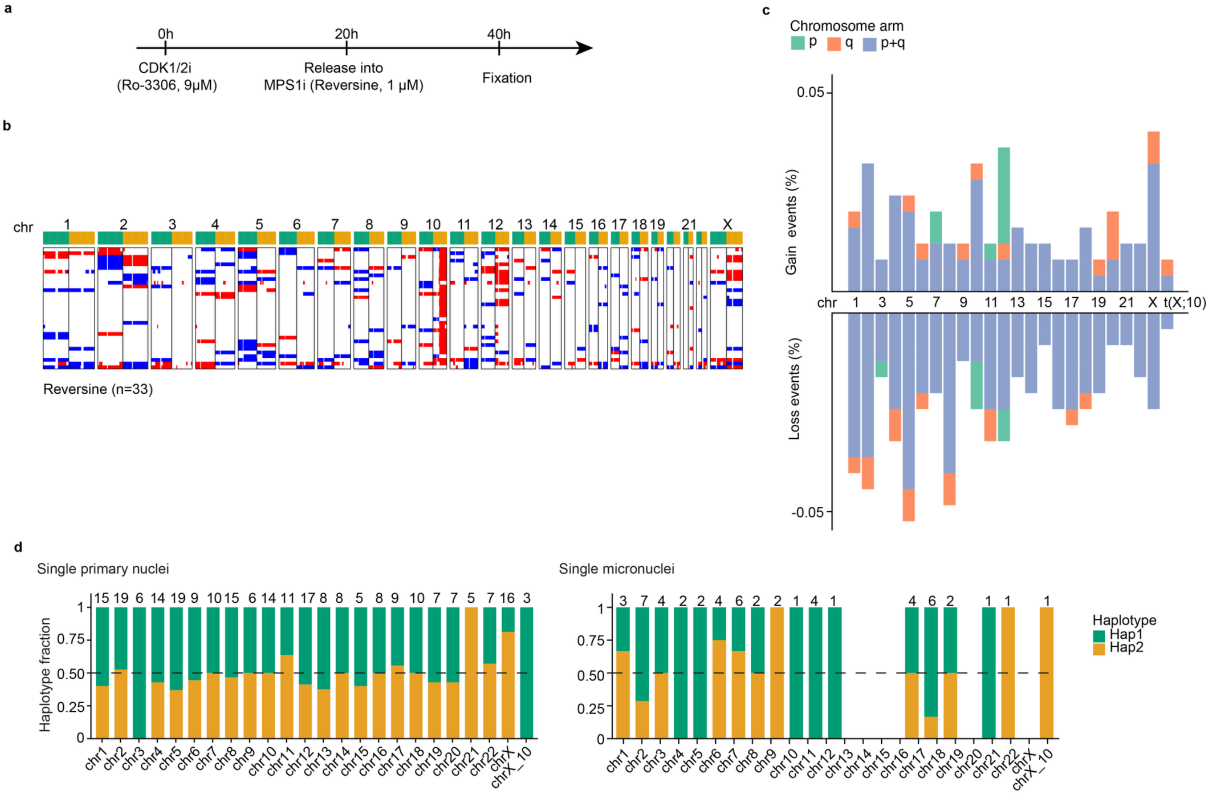



**Supplementary Fig. 8 Profiling of mis-segregation events after MPS1 inhibitor treatment using reversine.**

a. Experimental design.

b. Heatmap of mis-segregation events in single primary nuclei for samples treated with reversine (n=33). Top annotation: Haplotype. Colour indicate gain (red) and loss (blue) events.

c. Fraction of mis-segregation events pertaining to each chromosome of all mis-segregation events in primary nuclei after treatment with reversine, stratified by chromosome and/or chromosome arm. Top: Fraction of events gained in primary nuclei. Bottom: fraction of events lost in primary nuclei.

d. Fraction of haplotype for mis-segregated chromosomes in single primary nuclei (left) and single micronuclei (right) after reversine treatment. Number of events profiled is shown above each bar.

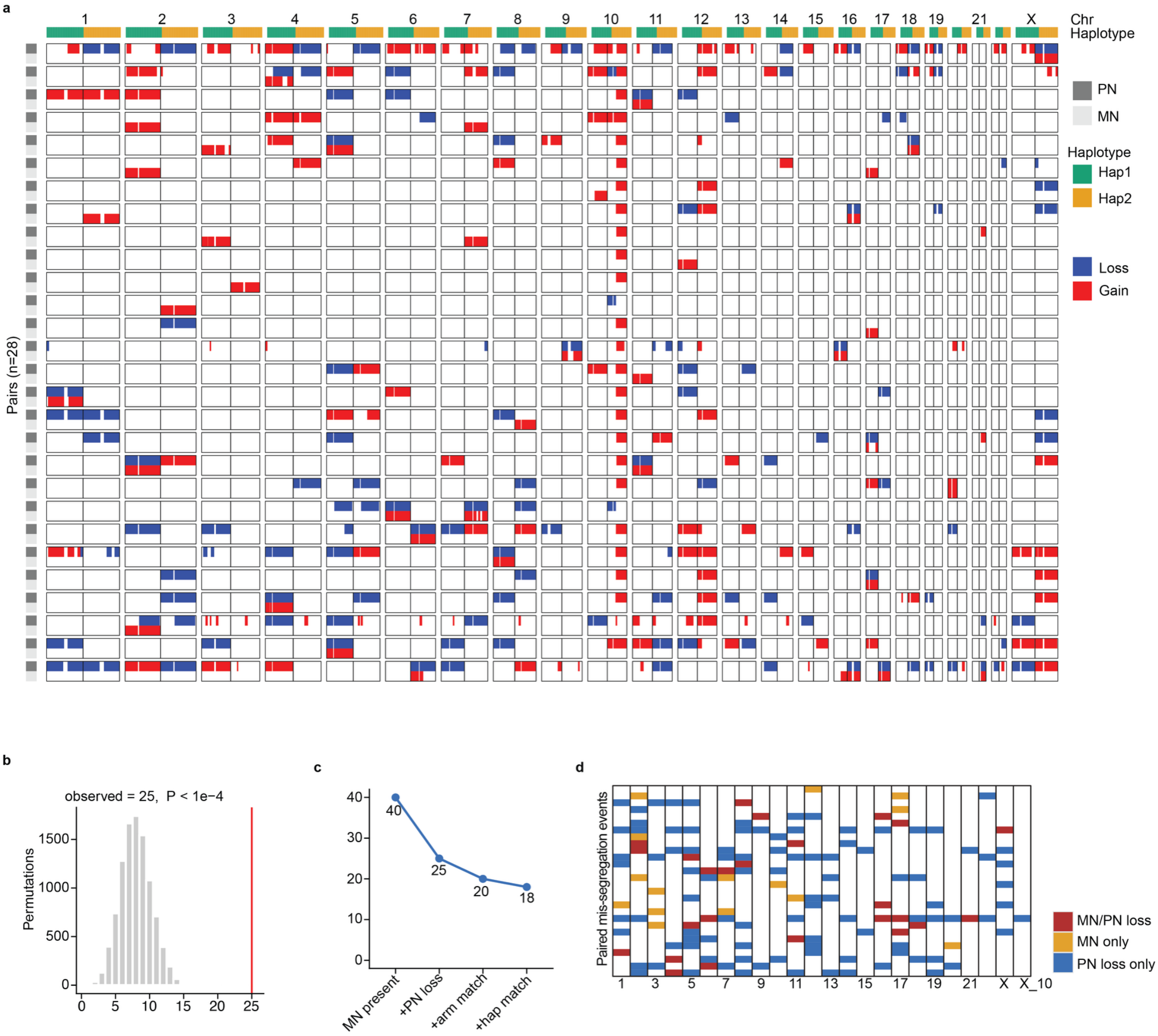


**Supplementary Fig. 9 Profiling of primary nuclei and their corresponding micronuclei after reversine treatment.**

a. Heatmap of mis-segregation events in single micronuclei and their corresponding primary nuclei (n = 28 pairs) after reversine treatment. Top annotation: Haplotype. Left annotation: Primary nucleus/ micronucleus. Colours indicate gain (red) and loss (blue) events.

b. Chromosome loss from the primary nucleus and micronuclear content co-occur more often than expected by chance in paired data from reversine treated samples. Primary-nucleus loss / micronucleus co-occurrence counts across 10,000 permutations. One-sided permutation test.

c. Number of micronucleated chromosomes (MN present), number of events in which these were lost in the primary nucleus (+PN loss), number of events where these match on chromosome arm level (+arm match) and number of events in these match on haplotype level (+hap match) after reversine treatment.

d. Heatmap showing chromosomal location of events where a chromosome is lost in the primary nucleus and present in the micronucleus (red), only present in the micronucleus (yellow) or only lost in the primary nucleus (blue) in micronucleus/primary nucleus pairs, after reversine treatment.

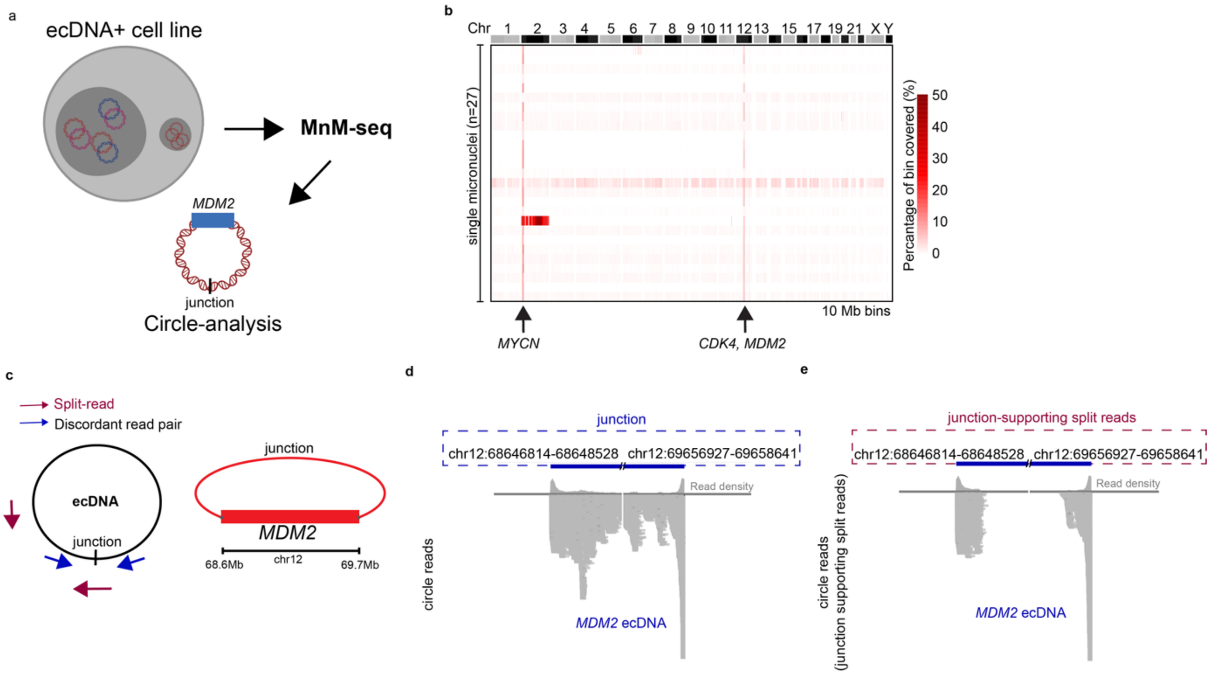



**Supplementary Fig. 10 MnM-seq profiles cancer cell lines and *recovers micronucleated extrachromosomal DNA (ecDNA)* using Circle-analysis.**

a. Experimental set-up. MnM-seq was performed on the ecDNA+ cell line TR-14 and the structural origin of the MDM2 ecDNA assessed. Data were taken from ref[1].

b. Genome-wide heatmap showing percentage of bins covered in single micronuclei (n=27) from the ecDNA+ cell line TR-14 (10 Mb bins). Amplified regions on ecDNA are marked with an arrow.

c. Circle-analysis workflow (adapted from ref[2]). Left: Paired-end sequencing data is extracted for junction spanning split-reads and discordant read pairs to indicate potential circular regions. Right: Structure of the MDM2-ecDNA in the TR-14 cell line.

d. IGV-snapshot of circular reads from single micronuclei (n=27) pseudobulk data.

e. IGV-snapshot of junction spanning split reads from single micronuclei (n=27) pseudobulk data.

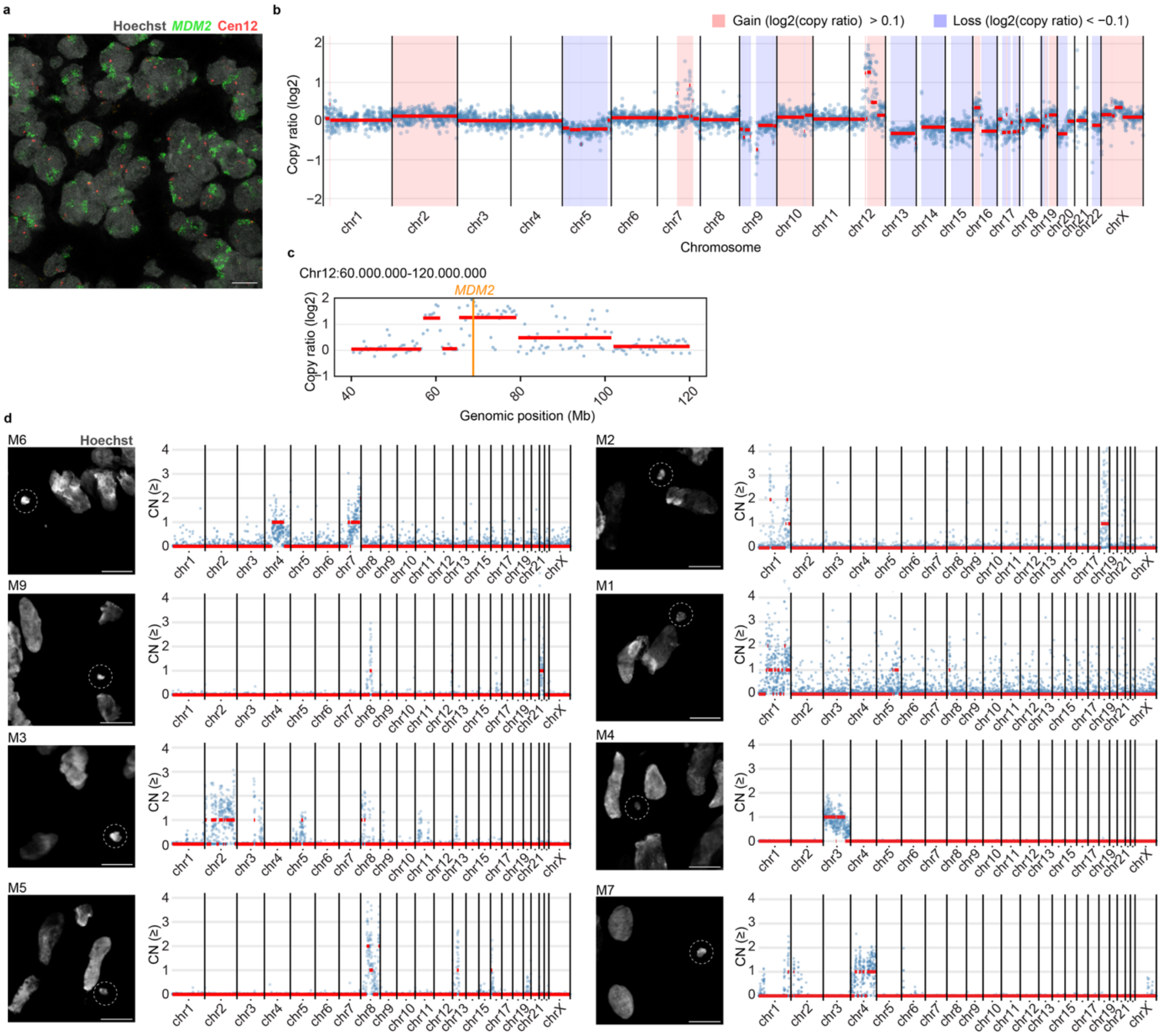


**Supplementary Fig. 11 MnMs-eq profiles micronuclei from a DDLPS patient.**

a. Photomicrograph for fluorescence in-situ hybridisation (FISH) for *MDM2* (green) and Cen12 (red) shows an *MDM2* amplification in a DDLPS patient. Scalebar: 10 µm.

b. Genome-wide copy number profile (Log2 copy ratio, 500 kb bins) of a DDLPS patient from low input bulk sequencing. Red indicates a relative copy number gain (Log2 copy ratio > 0.1); blue: relative copy number loss (Log2 copy ratio < -0.1).

c. Copy number profile (Log2 copy ratio, 500 kb bins) of chr12:60,000,000-120,000,000 showing a *MDM2* (orange line) amplification in low input bulk sequencing.

d. Micronuclear structures sequenced from Fig. 4d (except samples M8 and M10). Left: Photomicrograph from confocal imaging showing the micronucleus sequenced (white arrow). Scalebar: 10 µm. Right: Copy number profile. Per bin (500 kb) genomic copy number (dots) and segmentation (line) are shown.
